# Gold Nanorod-Based Shape-Shifting Probe for the Detection of Human Telomeric G-Quadruplex DNA Structure

**DOI:** 10.64898/2026.11.30.770254

**Authors:** Selin Özkan, Özgül Persil Çetinkol, Mehrdad Forough

## Abstract

The widespread presence of G-rich sequences within the telomeric and promoter regions of various organisms, and their ability to form G-quadruplex structures, play a pivotal role in mediating several essential biological processes, from replication and genomic instability to cancer progression. Telomeric DNA is among the most extensively studied for its capacity to form G-quadruplex structures. The detection of human telomeric G-quadruplex is crucial due to its involvement in vital cellular processes. Accordingly, the development of straightforward, novel, and selective detection platforms for G-quadruplex structures has become a primary focus of recent research endeavors. Herein, a novel and straightforward colorimetric detection platform using gold nanorods (GNRs) was developed for the detection of Tel24 G4 structure. The unique properties of longitudinal and transverse localized surface plasmon resonance (LSPR) exhibited by the cetyltrimethylammonium bromide (CTAB)-capped GNRs serve as the foundation of the developed sensing platform. Under the optimum conditions ([CTAB]=0.01 M, [HCl]=28.0 mM, 10 min incubation at 60°C), a linear dynamic range from 0.371 to 0.909 µM, with a detection limit of 0.16 µM was determined using the changes observed in the intensity and location of the longitudinal and transverse LSPR peaks of GNRs with increasing concentration of Tel24 G4 DNA. The platform was found to be selective to Tel24 G4 structure upon evaluation of the developed probe’s response to various oligonucleotide structures, encompassing other available G4 DNA configurations, single, double, and triple-stranded oligonucleotides. In brief, the developed platform has proven to be highly selective in addition to its simplicity, and cost-effectiveness.

## 1. Introduction

Telomeres, found at the end of the chromosomes, are highly regulated dynamic nucleoprotein structures and play a vital role in stabilizing and protecting eukaryotic chromosomes. Ensuring the continued proliferation of cells relies on telomeres and the telomerase enzyme [1]. They consist of tandemly repeated nucleic acid sequences that are associated with protective proteins [2]. The primary function of telomeres is to prevent the misrecognition of chromosome ends as DNA double-strand breaks that could lead to the improper initiation of DNA damage repair processes, resulting in telomere-telomere fusion and genomic instability. Therefore, along with the telomerase, they are known to possess a crucial role in aging [3] and are implicated in cancer development [4].

The tandem nucleic acid repeat of telomeres in humans is the TTAGGG hexanucleotide sequence. The length of this tandem repeat in telomeric DNA can vary from 5 to 15 kb, depending on the cell type and replication history [5]. The end of the human telomere has a G-rich 3′ single-stranded overhang, which is crucial for chromosome protection [6]. This G-rich overhang can potentially adopt a G-quadruplex (G4) configuration [7], although the precise mechanism of this phenomenon *in vivo* remains an active research subject [8]. The formation of G4s in different G-rich sequences is known to be kinetically fast and thermodynamically stable under physiological conditions [9]. Numerous studies have revealed the potential of the formation of G4 structures playing diverse roles *in vivo*, including telomere capping [10], regulation of replication initiation [11], and transcription [12]. They have also been shown to impede replication fork progression [13], contribute to genomic deletions [14], mutations, and recombination events [15]. To facilitate telomerase access to the 3′ ends of chromosomes, cells must unfold these structures into a single strand. Failure to properly regulate G4 structures, whether due to uncontrolled formation or breakage, disrupts cellular functions, and has been linked to various illnesses and genetic instability [16–20]. Therefore, G4 structures along with the telomeres and the telomerase have been linked to various diseases such as premature aging [21], amyotrophic lateral sclerosis (ALS) [22], frontotemporal dementia (FTD) [23], and cancer [4,16,24]. For instance, one intriguing strategy in cancer treatment involves the discovery of new ways for the stabilization of telomeric G4, which can effectively suppress telomere lengthening in cancer cells [25]. As a result, the identification and detection of human telomeric DNA and/or telomerase activity in the cell have garnered significant attention in recent years. As tabulated in **Table 1**, while numerous detection platforms for telomerase activity and human telomeric RNA are available in the literature, there are fewer pieces of evidence and reports for sensitive and straightforward detection platforms for human telomeric G4 structures.

**Table 1.** Previously reported detection platforms for human telomeric DNA and telomerase activity.

| Biomolecule | Detection Method | Detection Platform | LDR<sup>a</sup> | LOD<sup>b</sup> | Year | Reference |
|---|---|---|---|---|---|---|
| Human Telomeric G4 | Fluorescence | Cu-CC<sup>c</sup> | 60-160 nM | 15.8 nM | 2023 | [26] |
| Telomerase Activity | DPV<sup>d</sup> | Fc-AuNP<sup>e</sup> | 1-5000 cells/mL | 1 cells/mL | 2023 | [27] |
| Telomerase Activity | Fluorescence | ddHECTelo<sup>f</sup> | 6.3-625 MCF-7 cells/μL | 6.3 MCF-7 cells/μL | 2023 | [28] |
| Telomere DNA (consisting of 10, 22, 40, and 64 nucleotides) | UV-vis Spectroscopy | AgNCs<sup>g</sup> | 5-110 nM, 3-50 nM, 1-40 nM and 0.6-15 nM | 1.41, 1.21, 0.23, and 0.22 nM | 2023 | [29] |
| Telomerase Activity | UV-vis Spectroscopy | P-DNANS<sup>h</sup> controlled GNP | 30-2400 cells | 10 cells | 2023 | [30] |
| Telomeric DNA | Fluorescence | hollow spherical COF-100%N<sub>3</sub><sup>i</sup> | 0.05-10 nM | 50 pM | 2022 | [31] |
| Telomeric Dimeric G4 | Fluorescence | HPTA-1<sup>j</sup> | 0-2.4 μM | 0.18 μM | 2021 | [32] |
| Telomerase Activity | Cas9-mediated TL-LFA<sup>k</sup> | GNPs | - | 1 Hela cells | 2021 | [33] |
| Telomerase Activity | Fluorescence | CRISPR/Cas12a | 57-5.7 × 10<sup>5</sup> cells/mL | 57 cells/mL | 2021 | [34] |
| Telomerase Activity | Fluorescence | CHA-DNAzyme<sup>l</sup> | 10-1000 HeLa cells/mL | 7 HeLa cells/mL | 2021 | [35] |
| Human Telomeric G4 | Fluorescence | Hemin@Ce-MOF<sup>m</sup> | 1.6-39.7 nM | 665 pM | 2021 | [36] |
| Telomerase Activity | UV-vis Spectroscopy | GNPs | 15-500 cells/μL | 8 cell/ μL | 2021 | [37] |
| Human telomerase RNA | UV-vis Spectroscopy | CHA<sup>n</sup>-propelled 3D DNA amplifier | 0-50 nM | 41 pM | 2020 | [38] |
| Telomerase Activity | Paper-based | GNPs seeding and enlargement | 6-2500 cells | 6 cells | 2020 | [39] |
| hTR<sup>o</sup> | Photoelectrochemistry | CHA/HB-HCR<sup>p</sup> | 200 fM-20.0 nM | 17.0 fM | 2019 | [40] |
| Telomerase Activity | Spectrophotometer | DNA ends-based silver nanoparticle | 1-50 cells/μL | 1 cell/μL | 2018 | [41] |
| Telomerase Activity | FRET<sup>q</sup> | A smart DNA tweezer | 280-2850 cells/μL | 141 cell/μL | 2018 | [42] |
| Human Telomeric G4 | Fluorescence | Tetrazolyl pyrene nucleoside | - | - | 2017 | [43] |
| Telomerase Activity | SERS<sup>r</sup> | Nanogap-rich GNW<sup>s</sup> | - | 0.2 cells/mL | 2017 | [44] |
| hTR-DNA | Fluorescence | Hairpin DNA | 0.001-1 nM | 0.3 pM | 2017 | [45] |
| Telomerase Activity | Spectropho-tometer | TMB<sup>t</sup> | 10-1000 HeLa cells | 5 HeLa cells | 2017 | [46] |
| Telomerase Activity | Fluorescence | CCP-based FRET<sup>u</sup> | 30-1000 cells/mL | 5 cells/mL | 2017 | [47] |
| Telomerase Activity | SERS | EG-TiO<sub>2</sub><sup>v</sup> | 2.1×10<sup>-15</sup>-3x10<sup>-11</sup> IU | 2.07x10<sup>-16</sup> IU | 2017 | [48] |

<sup>a</sup> LDR-Linear Dynamic Range
<sup>b</sup> LOD- Limit of Detection
<sup>c</sup> Cu-CC-Copper Curcumin Cysteine
<sup>d</sup> DPV-Differential Pulse Voltammetry
<sup>e</sup> Fc-AuNP-Ferrocene (Fc)-Capped Gold Nanoparticle
<sup>f</sup> ddHECTelo-Droplet Digital Hyperbranched Amplification Enhanced CRISPR/Cas12a-Based Telomerase Detection Platform
<sup>g</sup> AgNCs- Silver Nanoclusters
<sup>h</sup> P-DNANS- Palindromic DNA Nanospheres
<sup>i</sup> COF-100%N3- Covalent Organic Frameworks and Polycondensation of the Nonplanar 2-(2-Azidoethoxy)Ethoxy Group
<sup>j</sup> HPTA-1- 4-(2-(Naphthalen-2-Ylmethylene)Hydrazinyl)-N-Phenyl-6-(Pyrrolidin-1-Yl)-1,3,5-Triazin −2-Amine
<sup>k</sup> TL-LFA- Triple-Line Lateral Flow Assay
<sup>l</sup> CHA-DNAzyme-Catalytic Hairpin Assembled DNAzyme
<sup>m</sup> Hemin@Ce-MOF-Hemin Conjugated Fluorescent Cerium-Based Metal-Organic Framework
<sup>n</sup> CHA- Catalyzed Hairpin Assembly
<sup>o</sup> hTR-Human Telomerase RNA
<sup>p</sup> CHA/HB-HCR- Catalyzed Hairpin Assembly Hyperbranched Hybridization Chain Reaction
<sup>q</sup> FRET- Fluorescence Resonance Energy Transfer
<sup>r</sup> SERS- Surface-Enhanced Raman Scattering
<sup>s</sup> GNW-Gold Nanowire
<sup>t</sup> TMB- 3,3′,5,5′-Tetramethylbenzidine
<sup>u</sup> CCP-based FRET-Cationic Conjugated Polymer-Based Fluorescence Resonance Energy Transfer
<sup>v</sup> EG–TiO<sub>2</sub>-Electrochemical Deposition of Graphene onto TiO<sub>2</sub> Nanoarrays

Accordingly, here we have developed a facile, straightforward colorimetric detection platform that is specific to human telomeric G4 using gold nanorods (GNRs). As reported in numerous studies in the literature, GNR-based sensors can selectively detect a wide range of target analytes from small molecules [49] to nucleic acid [50], protein [51], leading to a sensitive, visually striking color change that resembles a rainbow and can be readily observed by the naked eye [52]. GNRs are exceptional plasmonic nanostructures for the design of colorimetric detection platforms. Their potential arises from their intense longitudinal surface plasmon resonance (LSPR) in the visible or near-IR regions, which is remarkably sensitive to their aspect ratio (AR) and the local dielectric constant of the surrounding medium [53]. More details about GNRs and their specific optical properties are presented in section **S1** in Supporting Information (SI). Readers who are interested in these details are recommended to refer to SI.

Our developed platform for the quantitative analysis of human telomeric G4 DNA, (TTAGGG)_4_, employs two distinct sensing strategies involving aggregation and etching of GNRs. Varying the concentrations of the analyte, without a need for any modification or functionalization of the GNRs, results in a color transition from purple to blue due to a change in the aspect ratio of GNRs and their concurrent aggregation. The suggested detection platform demonstrates notable selectivity for (TTAGGG)_4_, (Tel24) when compared to a range of other G4 structures, as well as to single-, double-, and triple-stranded DNAs (see **Table S1**). Furthermore, it delivers a satisfactory sensitivity for the target analyte within a detection range of 0.371 to 0.909 µM. We believe that this novel and time-efficient colorimetric detection approach can open new avenues for the optical detection of G4 DNA structures, especially cancer biomarkers by harnessing the inherent advantages of GNRs.

## 2. Experimental

### 2.1. Reagents and Chemicals

Gold (III) chloride trihydrate (HAuCl_4_.3H_2_O, 99.9%), L-ascorbic acid (C_6_H_8_O_6_, 99%), potassium chloride (KCl, 99.6%), potassium phosphate monobasic (KH_2_PO_4_, 99.9%), potassium phosphate dibasic (K_2_HPO_4_, >99.0%) were provided from Sigma-Aldrich (St. Louis, MO). Sodium borohydride (NaBH_4_, 96%), and silver nitrite (AgNO_3_, 99.5%) were obtained from Merck (Darmstadt, Germany). Hexadecyltrimethylammonium bromide (CH_3_(CH_2_)_15_N(Br)(CH_3_)_3_, >97.0%) was bought from ISOLAB (Wertheim, Germany). Hydrochloric acid (HCl, 35.4%) was purchased from BDH Chemicals (Poole, United Kingdom). Integrated DNA Technologies (IDT, Dresden, Germany) manufactured all oligonucleotides listed in **Table S1** and provided their corresponding extinction coefficients. All chemicals and reagents were used as received without further purification. All the buffers, samples, and solutions were prepared using Millipore water (Milli-Q, 18.2 MΩ cm^−1^).

### 2.2. Instrumentation

The absorption spectra of the synthesized GNRs as well as the developed probe were measured using a double beam JASCO V-730 UV-vis spectrophotometer (Easton, MD, USA) with a 10 mm quartz cell in the wavelength range of 350 to 1000 nm. A high contrast transmission electron microscope (CTEM) with an acceleration voltage of 120 Kv (FEI Tecnai G2 Spirit BioTwin, Hillsboro, OR, USA) was used to examine the size and morphology of the synthesized GNRs. The test solutions were drop-casted onto the commercially available carbon-coated copper grids before CTEM measurement, and the solvent was then allowed to evaporate at room temperature for 24 h. A Zetasizer Nano-ZS equipment (Malvern Instruments Ltd, Malvern, UK) was utilized for zeta (ζ)-potential and dynamic light scattering (DLS) measurements. The hydrodynamic sizes were obtained by cumulant analysis of the autocorrelation data, and 1.0 mL of the synthesized colloid (both in the presence and absence of the target analyte) was tested with a particle size analysis instrument. Zeta-potential values were determined from electrophoretic mobility values to determine the nature of the electrostatic potential near the surface of the particles. Mean values were obtained from three independent measurements. Thermal denaturation studies of nucleic acid structures were carried out using a Cary 8454 UV-vis photodiode array spectrophotometer with an Agilent 89090A Peltier unit (Santa Clara, CA, USA) at a 2°C/min increment. Circular dichroism (CD) measurements were performed in the wavelength range of 200 to 550 nm using a Jasco-1500 spectropolarimeter equipped with a CTU-100 Circulating Thermostat Unit (Easton, USA) at a scanning speed of 100 nm/min and 4-sec data integration time. An iPhone 14 Pro Smartphone was used to capture digital pictures. Unless stated otherwise, all data were analyzed using Igor Pro (WaveMetrics, Lake Oswego, OR, USA).

### 2.3. Synthesis of GNRs

A slightly modified seed-mediated growth technique, first suggested by Nikoobakht & El-Sayed [54], was used to synthesize GNRs. To prepare the seed solution, 5.0 ml of 0.1 M CTAB and 5.0 ml of 5.0 mM HAuCl_4_ solutions were mixed under stirring at 400 rpm for 1 min. Then, 600 µL of freshly prepared ice-cold NaBH_4_ solution (0.01 M) was added dropwise to the above mixture. The resulting solution exhibits a light brown hue. After stirring vigorously for another 2 min, the solution was incubated at 33°C for 1 h. 2.5 mL of a freshly prepared AgNO_3_ (6.0 mM) solution was added to 125 mL of 0.1 M CTAB solution under a continuous string, to prepare the growth solution. Then, 125 mL of 1.0 mM HAuCl_4_ solution was added slowly. After a gentle mixing, the color of the solution turned orange. Next, 1375 µL 0.1 M L-ascorbic acid (AA) solution was added, and a colorless growth solution was obtained. Finally, 300 µL of the seed solution was added to 250 mL of growth solution. The mixture was shaken for 10 s and then kept undisturbed at 33°C for 24 h to complete the growth of nanorods. A gradual color change was observed 20 min after shaking. The entire procedure was performed at 33°C incubation. The final product was centrifuged twice at 9000 rpm for 20 min to remove excess CTAB and remaining reagents. GNRs were redispersed in Milli-Q water and the stock was stored at +4°C.

### 2.3. Preparation and Characterization of Nucleic Acid Solutions

Each nucleic acid stock solution included a 2.3 µM strand of nucleic acid and was prepared in a 25 mM K-phosphate buffer (pH = 7.0) containing 70 mM KCl. The produced solutions were annealed by heating them in the water bath for 5 min at 95°C, followed by allowing them to cool down to room temperature overnight. Double and triple-stranded nucleic acid samples were prepared by adjusting the ratios as needed to achieve a final concentration of 2.3 µM.

Thermal denaturation studies were carried out with 2.0 µM Tel24 and 2.0 µM Tel24 in the presence of 28.0 mM HCl and 0.01 M CTAB. CD measurements were performed with the same solutions at 15°C, 60°C, and 80°C after 10 min of incubation. All samples were prepared freshly before analysis.

### 2.4. Colorimetric Detection of Tel24

For colorimetric detection of Tel24, 10.0 µL of 1.0 M HCl was added to 250 µL of 0.01 M CTAB-containing GNRs. After adding 100 µL of 2.3 µM Tel24 G4 DNA structure, the solution was vortex-mixed and incubated at 60°C for 10 min. Both visual inspection and UV-vis spectroscopy were used for monitoring the color change of the system. In addition to assessing various conditions for experiments, UV-vis spectroscopy was used to examine the selectivity and sensitivity of the system. The impact of CTAB concentration in the solution was observed under the following experimental conditions: 0.64 µM Tel24, 28.0 mM HCl, 60°C incubation temperature, and a 10 min incubation time. To quantify and optimize the required HCl concentration, various HCl concentrations were added to the system while the other parameters were kept constant. The effect of incubation temperature was then investigated while keeping a 10 min incubation time and constant concentrations of HCl and CTAB. Finally, the incubation time was observed under optimized conditions to determine its impact on the system.

## 3. Results and Discussion

### 3.1. Colorimetric Detection of Tel24

The response of the developed probe upon the addition of Tel24 in the presence of HCl was observed with UV-vis spectroscopy and visual inspection (**Figure 1**). The synthesized GNRs exhibited a red color with a transverse LSPR at 515 nm and longitudinal LSPR at 715 nm (the black spectrum). Upon the addition of HCl and Tel24, the color of the solution changed from red to purple and eventually to pale blue. As mentioned previously, aggregation and/or alteration to the form or size of GNRs might cause changes in the color of the GNR solution [55]. As depicted in **Figure 1**, neither HCl nor Tel24 induced a color or spectral change (blue and green dotted lines) individually. Nevertheless, when Tel24 was added in the presence of HCl and after a 10 min incubation at 60°C, a noticeable color change occurred. The observed color change was additionally monitored by UV-vis spectroscopy (red spectrum), revealing that the transverse LSPR shifted to 534 nm, while the longitudinal LSPR shifted to 675 nm. These findings indicated that the contribution of both the aggregation and the etching mechanisms to the observed spectral changes in the proposed probe was in good agreement with the reports in the literature [56,57].

**Figure 1.**
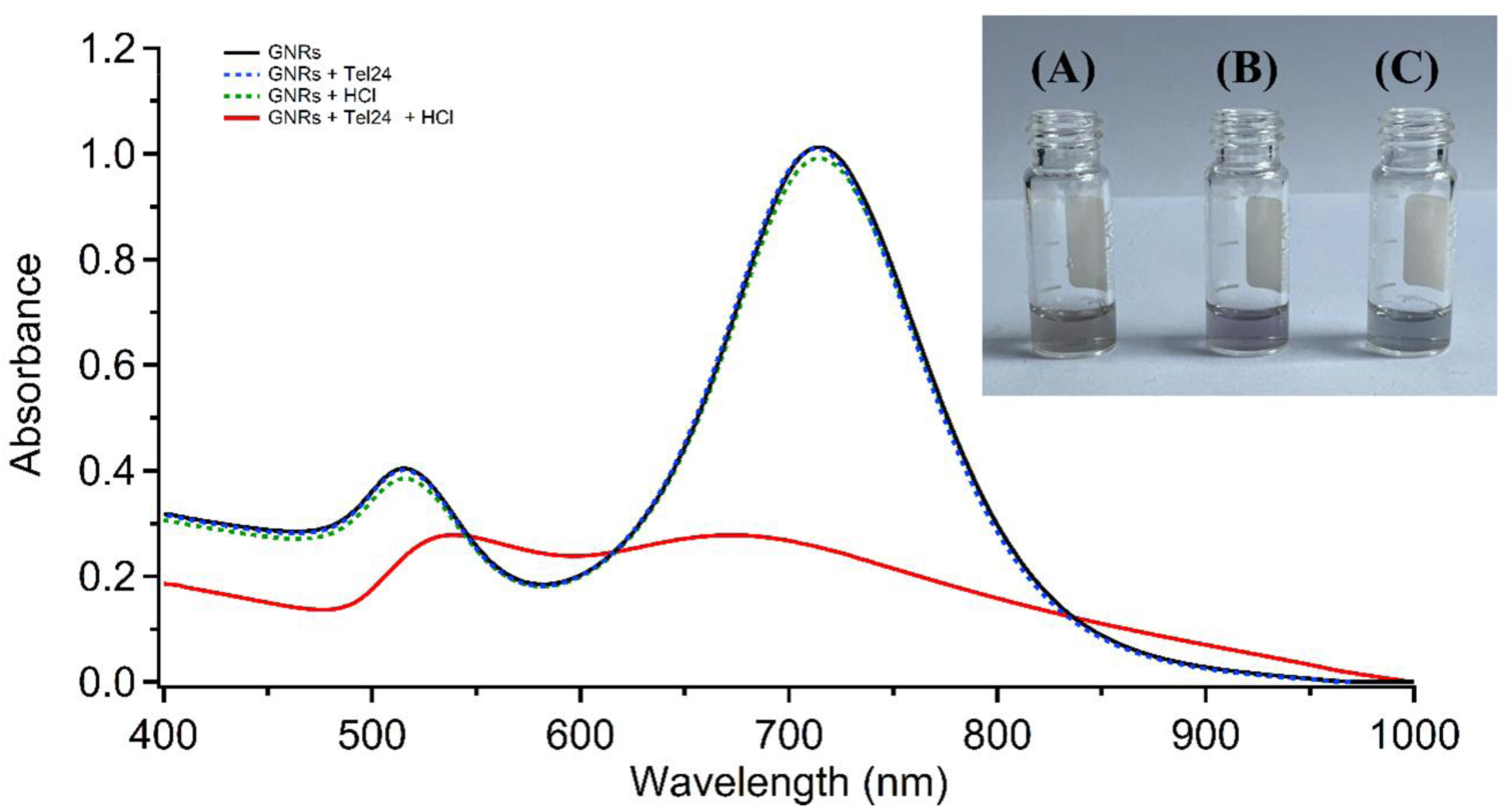
UV-vis absorption spectra of GNRs (black line), GNRs + HCl (green dotted line), GNRs + Tel24 (blue dotted line), GNRs + Tel24 + HCl (reaction mixture upon the addition of Tel24 in the presence of HCl after 10 min incubation (red line)); Experimental conditions: [HCl]=28.0 mM, [Tel24]=0.64 µM, Temperature: 60°C. Inset: The digital photographs of the step-by-step color change of GNRs after the addition of Tel24 under the optimized conditions. **(A):** Before incubation, **(B):** 6 min of incubation, **(C):** 10 min of incubation.

### 3.2. Characterization

To characterize the synthesized GNRs and examine the effect of Tel24 and HCl on the GNRs and response of the system, TEM, DLS, and Zeta potential analyses were performed for both the GNRs and the reaction mixtures after 6 and 10 min of interaction (after the addition of Tel24 and HCl). Following that, thermal denaturation studies and CD measurements were performed to understand the structural change of the G4 target DNA structure in the presence of HCl and CTAB.

As expected, TEM measurements revealed that GNRs exhibited colloidal dispersity (**Figures 2A, 2B, 2C**) and were consistent with similar reports in the literature [54]. According to the intensity results from DLS measurements, the width of GNRs was 2.12 ± 0.18 nm and their length was 46.13 ± 4.00 nm (**Figure S1** and **Table S2**). As shown in **Figures 2D**, **2E**, and **2F**, after being treated with the target analyte under acidic conditions for 6 min, GNRs exhibited a decrease in size from the tips and increased heterogeneity due to etching. GNRs are more susceptible to etching on their tips since tips are less protected by CTAB and their length decreases as they are being etched [58]. Under these conditions, slight aggregation was also witnessed. However, after 10 min of incubation, particle aggregation was dominant and monitored more clearly (**Figure 2G, H, I**). **Figure S2** illustrates the size distribution based on the intensity and zeta potential measurements of GNRs and reaction mixture after 6 min and 10 min incubation at 60°C. The synthesized GNRs were 46.13 ± 4.00 nm in size according to the DLS measurements (**Figure S1** and **Table S2**). After 6 min and 10 min of incubation, their size increased to 83.54 ± 13.41 nm (**Figure S3** and **Table S2**) and 156.73 ± 12.93 nm (**Figure S4** and **Table S2**), respectively. It is well-established that an increase in size observed in DLS measurements indicates aggregation [59].

**Figure 2.**
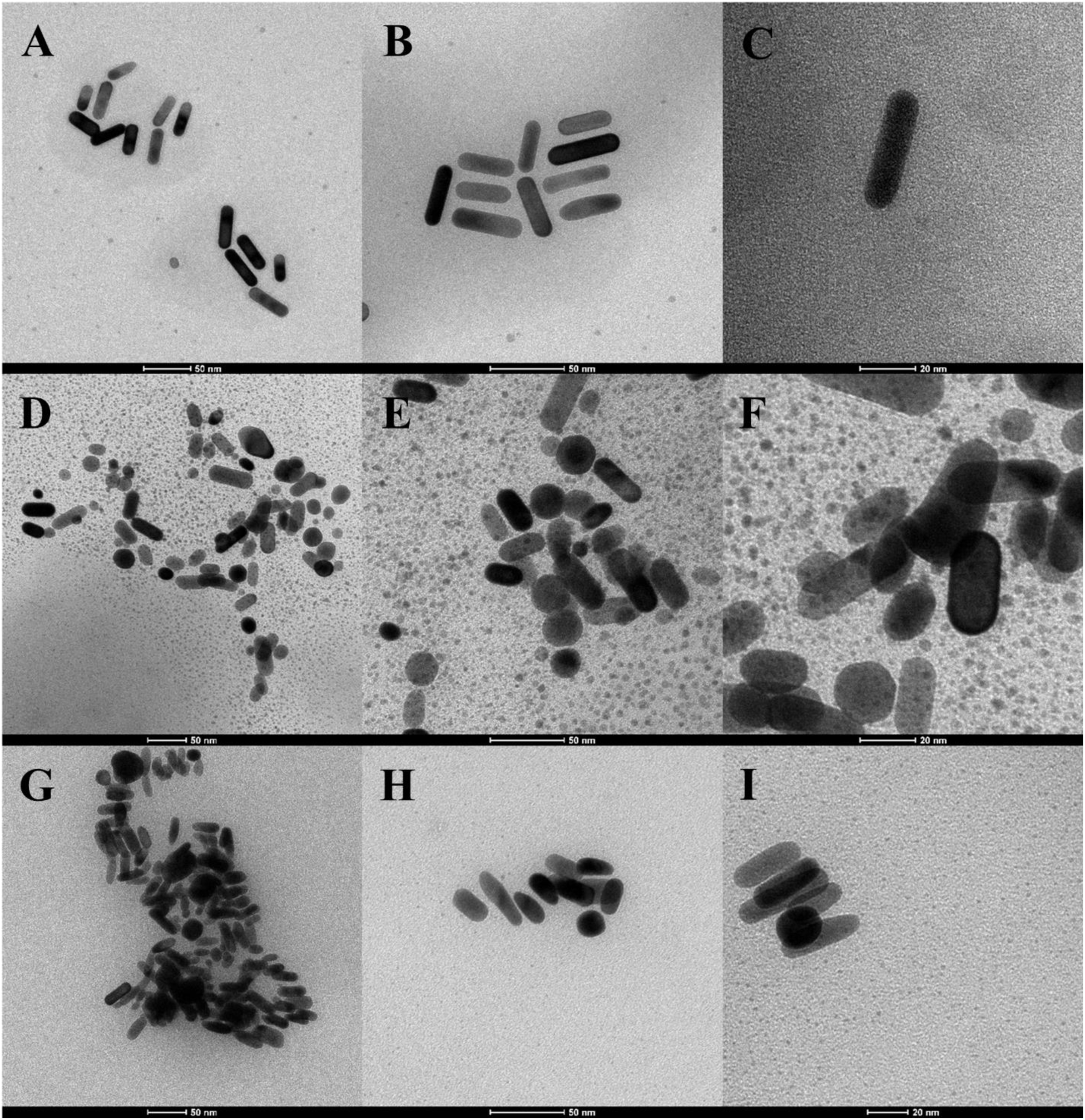
TEM micrographs of GNRs (**A**, **B**, and **C**), GNRs after 6 min (**D**, **E**, and **F**) and 10 (**G**, **H**, and **I**) min of incubation at 60°C following the addition of Tel24 and HCl. Experimental conditions: [HCl]=28.0 mM, [Tel24]=0.64 µM. Scale bars for the first and second columns are 50 nm and for the third column is 20 nm.

In our proposed sensing system, the observed aggregation after 6 min incubation was slightly less than the aggregation observed after 10 min incubation time. The mean zeta potential value of the GNRs in the probe solution was measured as 34.6 ± 5.59 mV. Following the addition of the Tel24 G4 structure, the value decreased to 26.9 ± 7.08 mV after a 6 min incubation and increased to 47.5 ± 6.73 mV after a 10 min incubation. It is expected that the unmodified GNRs have a positive zeta potential value due to the positively charged cetyltrimethylammonium group of CTAB [60]. The decrease in the zeta potential value is a possible indication of the size reduction of GNRs upon etching. As the size of GNRs decreased, fewer CTAB molecules were present on their surface, resulting in a reduction in their surface positive charge [61].

To assess the stability of the target G4, thermal denaturation studies of Tel24 G4 structure in the absence and presence of HCl and HCl+CTAB were performed. After determining the absorbance change at 295 nm with respect to temperature, thermal denaturation temperatures (T_m_) were calculated from the midpoint of the normalized sigmoid curve of the absorbance vs. temperature graphs [62]. T_m_s of Tel24, Tel24+HCl, and Tel24+HCl+CTAB were found as 59°C (**Figure S5**), 69°C (**Figure S6**), and 69°C (**Figure S7**), respectively.

The increase in the melting temperatures indicates the stabilization of G4 structures [63]. Accordingly, we observed that the increase in T_m_ of Tel24 upon the addition of HCl resulted in the stabilization of the Tel24 G4 structure under the optimized acidic conditions. G4 DNA structures that are stable at physiological conditions [64] and low pH values can cause G4 destabilization [65]. However, certain sequences are known to be able to form G4 structures at neutral to low pH values [66]. Additionally, it was reported that CTAB molecules form reverse micelle around G4 structures and increase their stability [67]. Being in perfect agreement with the reports in the literature, in our proposed system, the increase of the T_m_ of G4 in the presence of HCl+CTAB can be assessed as an indication of the stabilization of the G4 structure [66,68].

To further investigate the structural change of Tel24, CD measurements were conducted at 15°C. G4 structures are known to have three main topologies: parallel, antiparallel, and hybrid [69]. These topologies exhibit characteristic CD peaks. Parallel G4s possess a maxima peak of around 264 nm and a minima peak of around 245 nm. Antiparallel structures are known to have a positive peak at 295 nm and a negative peak at 260 nm. Hybrid G4s exhibit a positive peak around 295 nm, a positive shoulder peak at 260 nm, and a negative peak around 245 nm [70]. Accordingly, Tel24 had a hybrid structure before any treatment. As depicted in **Figure S8**, Tel24 had a maximum ellipticity of 8.59 mdeg at 289 nm, a shoulder peak of 5.60 mdeg at 271 nm, and a minimum peak of −1.98 mdeg at 237 nm. However, in the presence of HCl, Tel24 mostly lost its topology. On the other hand, when both CTAB and HCl were present, Tel24 was observed to adopt a parallel structure with +11.68 mdeg at 264 nm and −5.40 mdeg at 243 nm (**Figure S8**). Overall, our CD results confirmed the change in the conformation of Tel24 under the acidic environment and the presence of CTAB similar to the conformational changes observed in previous studies. Readers who need more details about the CD experiments results in terms of comparison with the published reports in the literature are referred to SI (section **S2**).

### 3.3. Optimization

To determine the optimal conditions for the developed colorimetric detection platform, the effect of certain parameters (CTAB and HCl concentrations, time, and temperature) that influence the sensing performance of GNRs was examined. The peak shift (in nanometers, nm) was used to determine the optimal conditions. CTAB, by reducing the Au^+^/Au reduction potential, is known to promote the redox process and enhance the etching of GNRs [71]. Moreover, CTAB contributes to colloidal stability through repulsive electrostatic interactions [72,73]. Accordingly, for the optimization process, first, the CTAB concentration was varied between 0 to 0.14 M in the presence of 28.0 mM HCl (incubation temperature and time were 60°C and 10 min, respectively). Correlating with UV-vis spectra (**Figure S9**), and the peak shift trend with increasing concentration (**Figure S10A**), it was determined that the highest and thus the optimum value for CTAB concentration was 0.01 M.

The rate of etching of GNRs has been reported to be impacted by the acid concentration and reaction temperature previously [74,75]. Accordingly, the influence of acid concentration on our system was observed by varying the HCl concentration from 0 to 33.0 mM. It was determined that 28.0 mM HCl caused the highest peak shift and was thus chosen as the optimum condition for further experiments after analyzing the peak shift trend (**Figure S10B**) and examining the obtained UV-vis absorption spectra (**Figure S11**).

Another significant factor influencing the sensitivity of the developed sensing system is temperature [76]. Subsequently, the temperature effect was fine-tuned within the range of 30°C to 90°C. This particular range was chosen to account for the fact that the tendency of CTAB surfactant to crystallize below 30°C [77]. The highest peak shift was observed at 80°C, as displayed in **Figure S10C**. However, as can be seen in the absorption spectra of GNRs upon the addition of the target analyte under the optimized conditions (**Figure S12**), the absorbance value of longitudinal LSPR of 60°C, was less than 80°C. Additionally, this high temperature that resulted in the highest peak shift can pose a risk for the unfolding of target G4 [78]. As shown in **Figure S7**, the Tel24 G4 structure was almost completely unfolded in the presence of HCl and CTAB at 80℃. On the other hand, it was mostly intact at 60 °C. To investigate the structural stability of Tel24 in the presence of HCl and CTAB, CD spectra were also collected at 60°C and 80°C after 10 min incubation. The obtained CD spectra confirmed the unfolding of the parallel structure with increasing temperature (**Figure S13**). Tel24 had a parallel topology with +11.68 mdeg at 264 nm and −5.40 mdeg at 243 nm. During the temperature optimization steps in our study, when incubated at 60°C, the positive peak at 264 nm decreased to +7.54 mdeg and the negative peak at 243 nm decreased to −3.60 mdeg, indicating an intact structure. However, after incubation at 80°C, the peaks almost disappeared, indicating the unfolding of the structure. Based on these results, the optimum temperature for the reaction was selected as 60 °C.

Interaction time is another key factor for the optimization of a sensing system [79]. In the method we developed, the response of the system after the addition of Tel24 in the range of 0-60 min was also investigated to determine the optimal response time, as shown in **Figure S10D**, and **Figure S14**. The optimum response time for the proposed system was selected as 10 min since it has the maximum peak shift value.

### 3.4. Selectivity

To investigate the selectivity of the system, 2.3 µM of various oligonucleotide structures including Tel24m1, Tel24m2, Tel24m3, Tel24m4, Tel24m5, Tel24comp, Pu22, VEGF, K-RAS, BCl-2, C-YMC, Her2/Neu1, RB, dA_32_, dT_32_, dA_32_dT_32_, dA_32_dT_32_dT_32_ was added to the probe solution, instead of Tel24 under the optimized conditions and the response of the system was then monitored. Among the structures examined, Tel24mx were the modified Tel24 sequences (see **Table S1**). Tel24m1 is another human telomeric G4 sequence with a single base change and Tel24m2, Tel24m3, Tel24m4, and Tel24m5 were designed by us and were meant to disrupt G-quartet planes or loops by the change of certain nucleotides (**Table S1**). GGGs of Tel24 were replaced with GTGs in Tel24m2, and with TGGs in Tel24m4. In Tel24m3, only the second consecutive GGG of Tel24 was replaced by TTT. In Tel24m5, the changes were on the loops not on the GGG planes where TTA was replaced by TTT. **Figure 3A** shows that Tel24 displayed a noticeable 39 nm blue shift upon its addition to the probe. Similarly, Tel24m1 caused a blue shift of 29 nm. Additionally, the introduction of VEGF, Her2/Neu1, and Tel24m2 led to an approximately 13 nm blue shift. While other mismatch sequences and the complementary sequence did not cause any significant peak shift. Among the mismatches, the lowest response was obtained in Tel24m3, as expected, with the whole consecutive GGG altered. A higher response was obtained with Tel24m2 and Tel24m4, where only one of the Gs is modified in a G-tetrad plane, which might be an indication of the presence of a folded but destabilized G4 structure. The adjustment of the loops was also observed to have a notable effect on the response of the probe.

**Figure 3.**
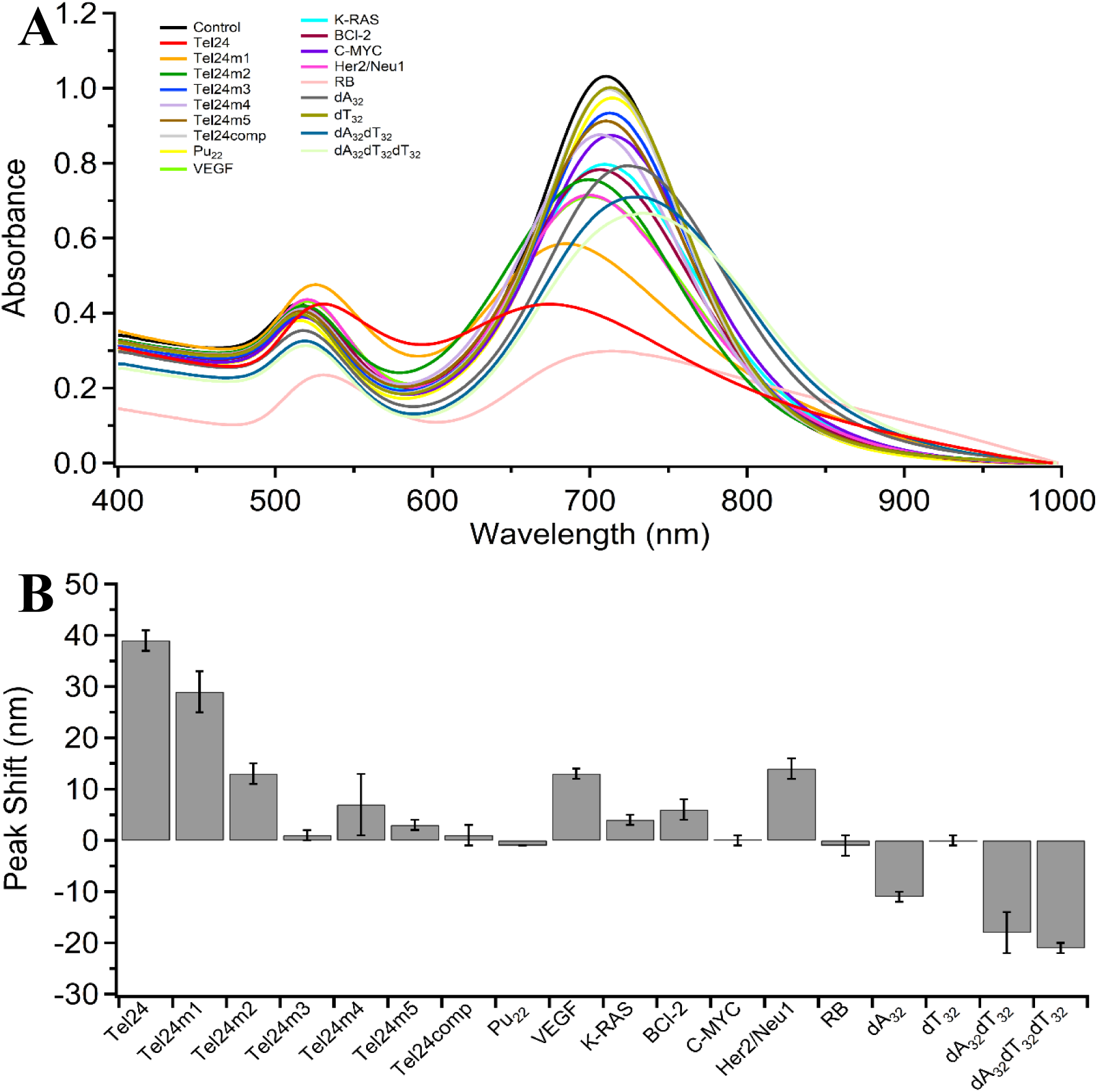
**A:** Selectivity studies for unmodified GNRs probe based on the addition of each nucleic acid structure. **B:** Bar graph depicting the peak shift vs. various under-examined nucleic acid structures for selectivity studies of unmodified GNRs probe, based on the addition of each nucleic acid structure under the specified experimental conditions: [CTAB]=0.01 M, [HCl]=28.0 mM, [DNA]=0.64 µM, Temperature: 60°C, Time: 10 min. The error bars indicate SD (n= 3).

In contrast, the single-stranded dA_32_, double-stranded dA_32_dT_32_, and triple-helical dA_32_dT_32_dT_32_ induced a negative peak shift in the system. As seen in **Figure 3A**, these nucleic acid structures caused an absorption decrease and peak broadening along with a slight red shift. This peak shift trend was associated with the aggregation of GNRs [80]. Previously, it has been reported that adenine has the greatest adsorption affinity towards Au among other DNA bases [81]. Although adsorbed DNA can prevent aggregation of gold nanoparticles, it may also induce aggregation due to ionic interactions [82]. Overall, our results clearly indicate the selectivity of the probe towards human telomeric G4 sequences (Tel24 and Tel24m1) and its possible use in the detection of human telomeric sequences.

### 3.5. Sensitivity

Finally, the sensitivity of the system was evaluated by using UV-vis spectroscopy upon the titration of Tel24 (between 0.043 and 0.941 µM) onto the probe solution under the optimized conditions. As depicted in **Figure 4A**, the gradual addition of Tel24 led to a decrease and blue shift of the peak. The linear relationship between Tel24 concentration and peak shift is presented in **Figure 4B**. The system exhibited a linear dynamic range from 0.371 to 0.909 µM with an R^2^ (Coefficient of determination) value of 0.9953. The linear regression line equation was y=50.894[Tel24]–15.365 and the LOD was calculated as 0.16 µM using the following equation:

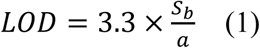

where S_b_ is the standard error of the intercept and a is the slope of the mean calibration curve [83].

**Figure 4.**
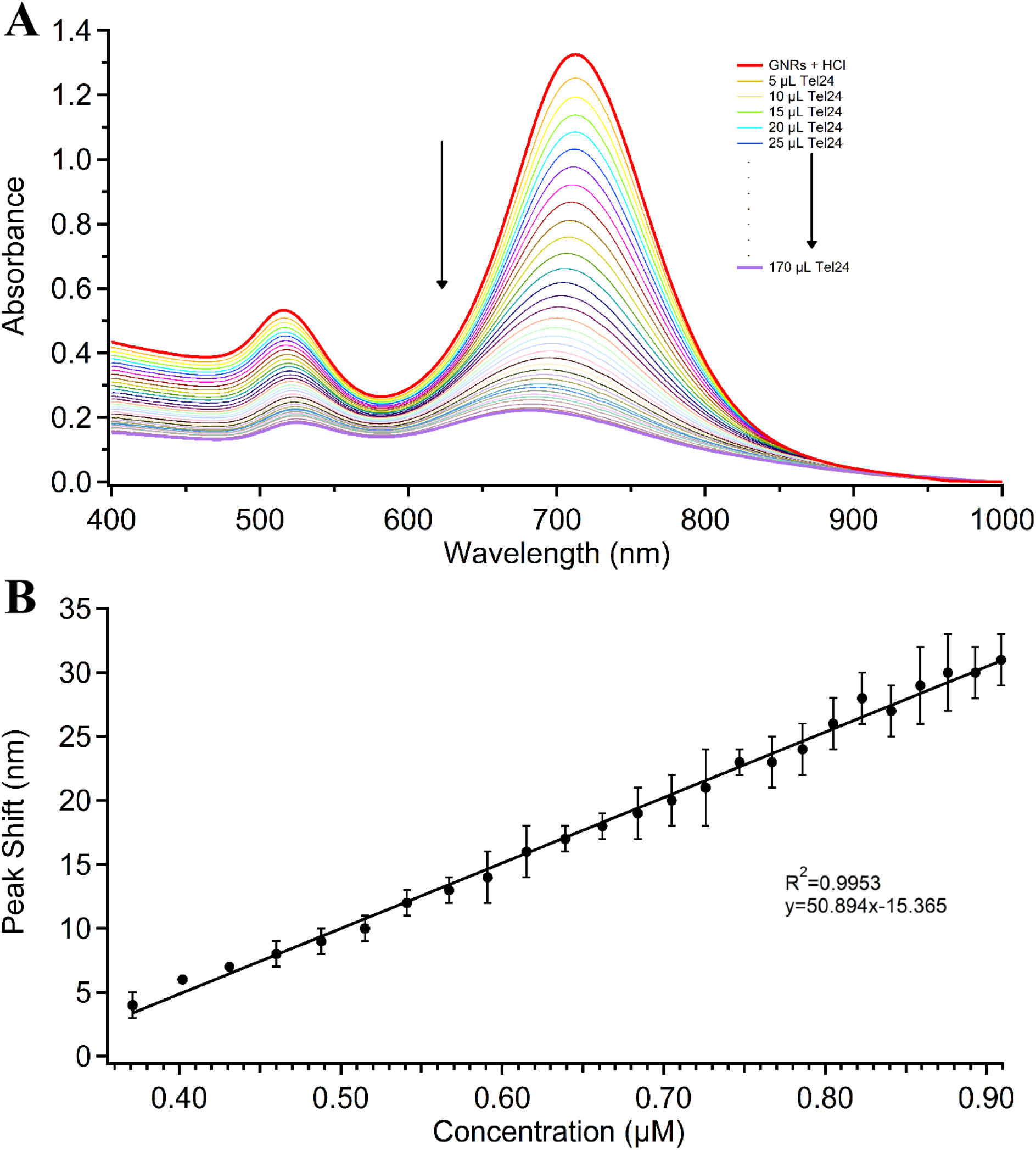
**(A):** UV-vis absorption spectra of GNRs with increasing concentration of Tel24 under the optimized conditions. **(B):** Plot of peak shift vs. Tel24 concentration, Experimental conditions: [CTAB]=0.01 M, [HCl]=28.0 mM, Temperature: 60°C. The error bars indicate SD (n= 3).

Among the detection platforms for human telomeric G4 listed in **Table 1**, our strategy provides a more straightforward, fast, and facile sensing method.

### 3.6. Proposed Mechanism

The results obtained using the proposed method indicate that both the etching and aggregation of GNRs significantly contribute to the detection of human telomeric G4 DNA, Tel24. The potential factors that are considered to plausibly induce etching and aggregation are provided below and represented in **Scheme 1**. Additional considerations and shreds of evidence in the literature are provided in SI (**section S3**).

**Scheme 1.**
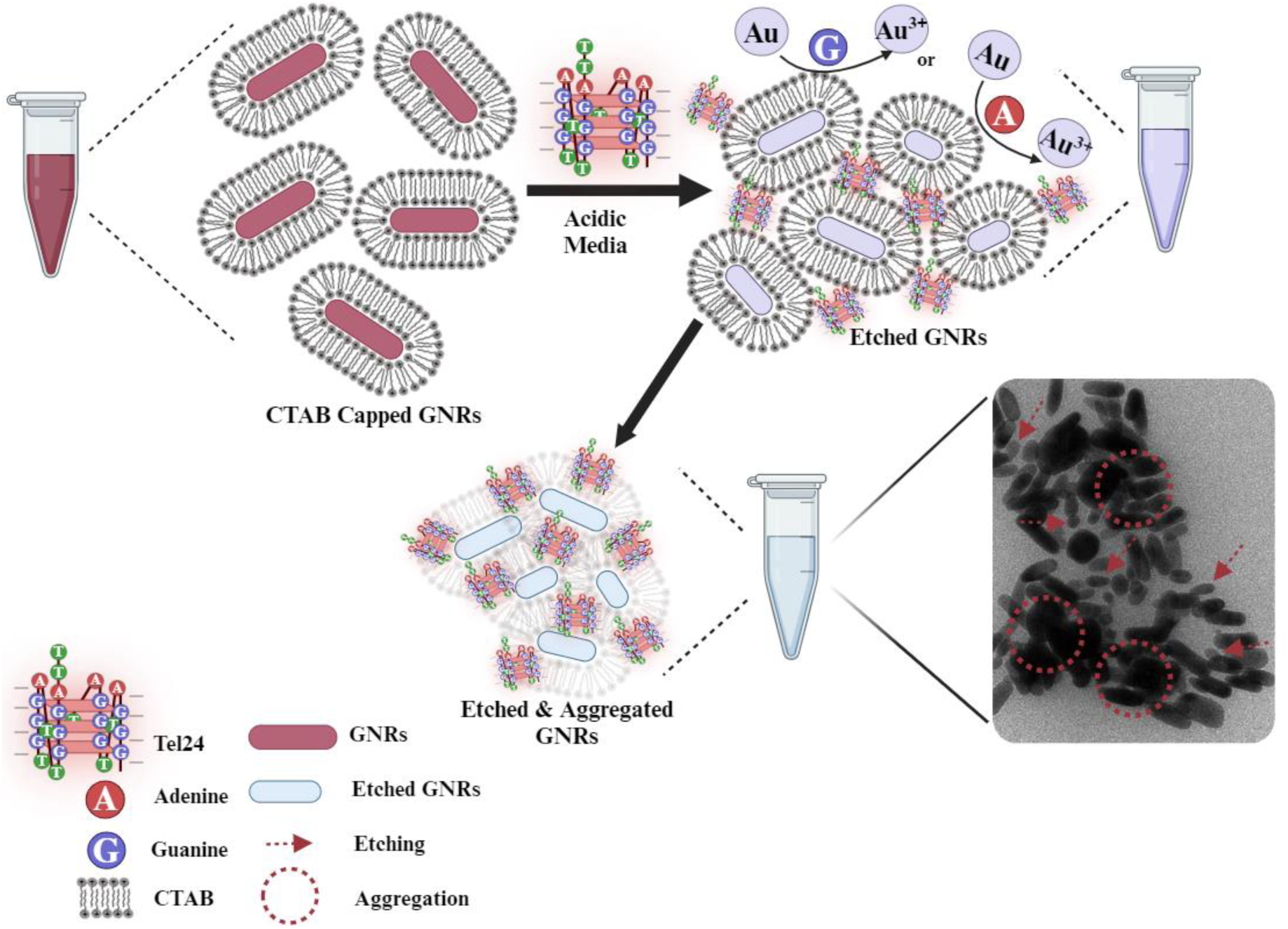
Schematic representation of proposed mechanism.

It is believed that in our system, the addition of the Tel24 sequence leads to the formation of Tel24-CTAB-GNR complexes, while the addition of Tel24 alone results in neutralization and causes the CTAB-GNRs to aggregate [84–90]. It has also been demonstrated that the acidic environment and the DNA’s structure (length and sequence), promote the induction of aggregation [91]. The aggregation behavior like the previously discussed systems is also believed to be influenced by the folding of the Tel24 and its sequence. Our findings indicate that sequence and secondary structure have a significant impact on aggregation behavior (See **section S3**, SI).

On the other hand, the observed etching of GNRs can be attributed to various other factors. However, a thorough literature review and the data obtained led to the conclusion that the direct etching strategy [71], where guanine and/or adenine serve as the direct etchants, is the most likely explanation for the observed phenomena in this study. In addition, the G-tetrad planes of Tel24 were disrupted in several ways (Tel24m2, Tel24m3, Tel24m4, Tel24m5) to investigate the possible impact of Tel24’s topology on etching. As mentioned in **section S3**, SI, the behavior of the system changed when different sequences were evaluated. These findings revealed that the etching of the GNRs may also be significantly influenced by G-tetrad formation and the presence of adenine.

As a result, while the exact mechanism of aggregation and etching cannot be precisely determined, it is hypothesized that the G-tetrad forming guanines and adenines present in the loop sequence, along with the parallel topology, are major contributors to the specific response of our probe to Tel24 G4 structure.

## 4. Conclusion

In this study, we developed a cost-effective, straightforward, and highly sensitive colorimetric detection platform for human telomeric G4 DNA (Tel24) using GNRs. The GNRs were synthesized via a seed-mediated growth approach, resulting in unique morphology and colloidal dispersion, as confirmed by TEM micrographs. The synthesized GNRs exhibited a red hue with transverse and longitudinal LSPR bands at 515 nm and 715 nm, respectively.

Upon the addition of the target analyte (Tel 24 G4) and after 10 min of incubation at 60°C in the presence of HCl, these bands shifted to 534 nm and 675 nm, changing the solution color from red to purple to light blue. Neither Tel24 nor HCl alone affected the LSPR bands. TEM results showed that the system’s response aligned with the observed LSPR shifts due to contributions of both aggregation and etching mechanisms. Optimization of parameters achieved the highest sensitivity with 0.01 M CTAB, 28.0 mM HCl, 60°C incubation, and 10 min of incubation. Zeta potential measurements and DLS analyses revealed GNR size changes from 46.13 ± 4.00 nm to 83.54 ± 13.41 nm and 156.73 ± 12.93 nm after 6 and 10 min, respectively, with zeta potential values shifting from +34.6 ± 5.59 mV to +26.9 ± 7.08 mV and then +47.5 ± 6.73 mV. The probe exhibited selectivity for human telomeric G4 sequences Tel24 and showed a detection limit as low as 0.16 µM with a linear dynamic range from 0.371 to 0.909 µM. This colorimetric platform offers great potential for facile visual detection in G4 DNA analysis/sensing strategies.

## Credit Authorship Contribution Statement

**Selin Özkan**: Methodology, Investigation, Formal analysis, Data curation, Writing-original draft, Writing-review & editing. **Özgül Persil Çetinkol**: Project administration, Methodology, Investigation, Visualization, Data curation, Writing-original draft, Writing - review & editing. **Mehrdad Forough**: Conceptualization, Supervision, Methodology, Investigation, Formal analysis, Data curation, Visualization, Writing-original draft, Writing-review & editing.

## Declarations of Competing Interest

This work has been supported by Middle East Technical University Scientific Research Projects Coordination Unit under grant number **TEZ-YL-103-2023-11348**.

## Acknowledgments

We sincerely acknowledge Assoc. Prof. İrem Erel Göktepe and her research group, for their help with DLS and Zeta-potential measurements. We also would like to thank the Middle East Technical University Central Laboratory for the TEM measurements. We would like to express our deepest appreciation to the Department of Chemistry and Faculty of Arts and Sciences, Middle East Technical University for all their support and the infrastructure. We also gratefully acknowledge the support provided by the Middle East Technical University Scientific Research Projects Coordination Unit (BAP) under grant number TEZ-YL-103-2023-11348.

## Supplementary materials

Additional information, experimental results, and data analysis including the Details about optical and sensory properties of GNRs, Comparison of CD results with the published reports in the literature, detailed description of the proposed mechanism, Size distribution results, UV-vis thermal denaturation profile, and circular dichroism curves of the samples, etc.

## Notes

### Competing Interest Statement

The authors have declared no competing interest.

