## Supplementary data for "Gold Nanorod-Based Shape-Shifting Probe for the Detection of Human Telomeric G-Quadruplex DNA Structure"

a. Department of Chemistry, Middle East Technical University, 06800 Çankaya, Ankara, TURKEY
b. Nanografi, METU Technopolis, 06531 Cankaya, Ankara TURKEY




| | |
|---|---|
| **S1.** Details about optical and sensory properties of GNRs. | S2 |
| **Table S1.** Sequences and extinction coefficients of oligonucleotides used in this study. | S3 |
| **Figure S1.** Size distribution of GNRs by intensity. (The same sample recorded 3 times.) **A:** the first peak of Record 1, **B:** the second peak of Record 2, **C:** the first peak of Record 2, **D:** the second peak of Record 2, **E:** the first peak of Record 3, **F:** the second peak of Record 3. | S4 |
| **Table S2.** Size distribution of GNRs by intensity of 0 min, 6 min, and 10 min of incubation under the optimized conditions. | S4 |
| **Figure S2.** Dynamic Light Scattering and Zeta Potential measurements of GNRs (**A** and **B**), GNRs after 6 min of incubation (**C** and **D**) and 10 min of incubation (**E** and **F**) at 60°C after the addition of Tel24 and HCl. Experimental conditions: [HCl]=28.0 mM, [Tel24]=0.64 µM. | S5 |
| **Figure S3.** Size distribution of GNRs by intensity after 6 min incubation under optimized conditions. (The same sample recorded 3 times.) **A:** the first peak of Record 1, **B:** the second peak of Record 2, **C:** the first peak of Record 2, **D:** the second peak of Record 2, **E:** the first peak of Record 3, **F:** the second peak of Record 3. | S6 |
| **Figure S4.** Size distribution of GNRs by intensity after 10 min incubation under optimized conditions. (The same sample recorded 3 times.) **A:** the first peak of Record 1, **B:** the second peak of Record 2, **C:** the first peak of Record 2, **D:** the second peak of Record 2, **E:** the first peak of Record 3, **F:** the second peak of Record 3. | S7 |
| **Figure S5.** UV-vis thermal denaturation profile of 2.0 µM of Tel24. | S8 |
| **Figure S6.** UV-vis thermal denaturation profile of 2.0 µM of Tel24 in the presence of 28.0 mM HCl. | S8 |
| **Figure S7.** UV-vis thermal denaturation profile of 2.0 µM of Tel24 in the presence of 28.0 mM HCl and 0.01 M CTAB. | S9 |
| **Figure S8.** CD spectra of Tel24, Tel24 + HCl, and Tel24 + HCl + CTAB. Experimental conditions: [Tel24]=2.0 µM, [HCl]=28.0 mM, [CTAB]=0.01 M. | S9 |
| **S2.** Comparison of CD results with the published reports in the literature. | S10 |




[*] **Corresponding Author:** Mehrdad Forough, E-mail: Mehrdad.forough@nanografi.com, Tel: +90312 285 85 09

| | |
| --- | --- |
| **Figure S9.** UV-vis absorption spectra of the GNRs upon the addition of Tel24 with different concentrations of CTAB (0-0.14 M). Experimental conditions: [HCl]=28.0 mM, [Tel24]=0.64 µM, Temperature: 60°C, after 10 min of mixing. | S11 |
| **Figure S10.** The effect of (**A**): CTAB concentration, (**B**): HCl concentration, (**C**): incubation temperature, and (**D**): reaction time on the response of GNRs to Tel24. The error bars indicate SD (n= 3). | S12 |
| **Figure S11.** UV-vis absorption spectra of the GNRs upon the addition of Tel24 with different concentrations of HCl (0-33.0 mM). Experimental conditions: [CTAB]=0.01 M, [Tel24]=0.64 µM, Temperature: 60°C, after 10 min of mixing. | S13 |
| **Figure S12**. UV-vis absorption spectra of the GNRs upon the addition of Tel24 at different temperatures (30.0-80.0°C) Experimental conditions: [Tel24]=0.64 µM, after 10 min. | S14 |
| **Figure S13.** CD spectra of 2.0 µM Tel24 in the presence of HCl and CTAB at 15°C, 60°C and 80°C. Experimental conditions: [Tel24]=2.0 µM, [HCl]=28.0 mM, [CTAB]=0.01 M. | S14 |
| **Figure S14.** UV-vis absorption spectra of the GNRs upon the addition of the target analyte for 0-60 min. Experimental conditions: [CTAB]=0.01 M, [HCl]=28.0 mM, [Tel24]=0.64 µM, Temperature: 60°C. | S15 |
| **S3.** Additional details about the proposed mechanism. | S15 |
| **Figure S15.** UV-vis thermal denaturation profile of 2.0 µM of VEGF. | S18 |
| **Figure S16**. UV-vis thermal denaturation profile of 2.0 µM of VEGF in the presence of 28.0 mM HCl and 0.01 M CTAB. | S18 |
| **Figure S17.** UV-vis thermal denaturation profile of 2.0 µM of Tel24m1. | S19 |
| **Figure S18.** UV-vis thermal denaturation profile of 2.0 µM of Tel24m1 in the presence of 28.0 mM HCl and 0.01 M CTAB. | S19 |
| **Figure S19.** UV-vis thermal denaturation profile of 2.0 µM of Pu22. | S20 |
| **Figure S20.** UV-vis thermal denaturation profile of 2.0 µM of Pu22 in the presence of 28.0 mM HCl and 0.01 M CTAB. | S20 |
| **Figure S21.** UV-vis thermal denaturation profile of 2.0 µM of Tel24m3. | S21 |
| **Figure S22.** UV-vis thermal denaturation profile of 2.0 µM of Tel24m3 in the presence of 28.0 mM HCl and 0.01 M CTAB. | S21 |
| **Table S3.** Melting temperatures of several oligonucleotides. | S22 |
| **Figure S23.** CD spectra of Tel24 at 15°C, 60°C and 80°C. | S22 |
| **Figure S24.** CD spectra of VEGF, VEGF + HCl, and VEGF + HCl + CTAB. Experimental conditions: [VEGF]=2.0 µM, [HCl]=28.0 mM, [CTAB]=0.01 M. | S23 |
| **Figure S25.** CD spectra of Tel24m1, Tel24m1 + HCl, and Tel24m1 + HCl + CTAB. Experimental conditions: [Tel24m1]=2.0 µM, [HCl]=28.0 mM, [CTAB]=0.01 M and Measurement temperature=15°C. | S23 |
| **Figure S26.** CD spectra of Pu22, Pu22 + HCl, and Pu22 + HCl + CTAB. Experimental conditions: [Pu22]=2.0 µM, [HCl]=28.0 mM, [CTAB]=0.01 M and Measurement temperature=15°C. | S24 |
| **Figure S27.** CD spectra of Tel24m3, Tel24m3 + HCl, and Tel24m3 + HCl + CTAB. Experimental conditions: [Tel24m3]=2.0 µM, [HCl]=28.0 mM, [CTAB]=0.01 M and Measurement temperature=15°C. | S24 |
| **Table S4.** Wavelengths of maxima and minima peaks and topologies of several oligonucleotides according to CD studies. | S25 |
| **References** | S26 |



### S1. Details about optical and sensory properties of GNRs

It is very well known that when a gold nanoparticle (GNP) or a nanostructure is exposed to light, it undergoes strong absorption and/or scattering at specific resonance wavelengths, which greatly depends on the nanoparticle/nanostructure's shape, size, and the dielectric environment [1]. This phenomenon, known as Localized Surface Plasmon Resonance (LSPR), presents many opportunities for novel applications for noble metal nanostructures [2]. Among other types of gold nanostructures, gold nanorods (GNRs) have drawn particular attention due to their unique optical properties that are often incredibly beneficial in colorimetric detection applications. GNRs typically exhibit two LSPR peaks, one for the transverse mode around 525 nm and the other for the longitudinal mode at 600 to 800 nm [3]. The position of the longitudinal mode peak strongly depends on the GNRs aspect ratio [4]. By altering the aspect ratio, GNRs have shown distinctive optical features, such as increased refractive index sensitivity and an adjustable longitudinal plasmon band, enabling them to exhibit exceptional qualities as LSPR-based biosensors [5]. The optical absorbance changes of GNRs serve as sensitive indicators for monitoring alterations in their surface chemistry [6] as well as changes in their orientation [7].

**Table S1.** Sequences and extinction coefficients of oligonucleotides used in this study.

| NAMES | SEQUENCES | EXTINCTION COEFFICIENT at 260 nm (L/(mole. cm) |
| --- | --- | --- |
| Tel24 | 5'-TTA GGG TTA GGG TTA GGG TTA GGG-3' | 244600 |
| Tel24m1 | 5'-TTG GGT TAG GGT TAG GGT TAG GGA-3' | 244300 |
| Tel24m2 | 5'-TTA GTG TTA GTG TTA GTG TTA GTG-3' | 239000 |
| Tel24m3 | 5'-TTA GGG TTA TTT TTA GTG TTA GTG-3' | 235200 |
| Tel24m4 | 5'-TTA TGG TTA TGG TTA TGG TTA TGG-3' | 236600 |
| Tel24m5 | 5'-TTT GGG TTT GGG TTT GGG TTT GGG-3' | 221000 |
| Tel24comp | 5'-CCC TAA CCC TAA CCC TAA CCC TAA-3' | 220400 |
| Pu22 | 5'-CGG GGC GGG CCG GGG GCG GGG T-3' | 178400 |
| VEGF | 5'-GGG CGG GCC GGG GGC GGG GTC CCG GCG GGG CGG GAG-3' | 338200 |
| K-RAS | 5'-GGG AAG AGG GAA GAG GGG GAG-3' | 232800 |
| BCl-2 | 5'-AGG GGC GGG CGC GGG AGG AAG GGG GCG GGA GCG GGG C-3' | 368200 |
| C-YMC | 5'-TGG GGG AGG GGT GGG GGA GGG GTG GGG GAA AGG G-3' | 352500 |
| Her2/Neu1 | 5'-AGG AGA AGG AGG AGG TGG AGG AGG AGG GC-3' | 315900 |
| RB | 5'-CGG GGG GTT TTG GGC GGC-3' | 164700 |

| | | |
|---|---|---|
| $dA_{32}$ | 5'-AAA AAA AAA AAA AAA AAA AAA AAA AAA AAA AA-3' | 387400 |
| $dT_{32}$ | 5'-TTT TTT TTT TTT TTT TTT TTT TTT TTT TTT TT-3' | 259800 |

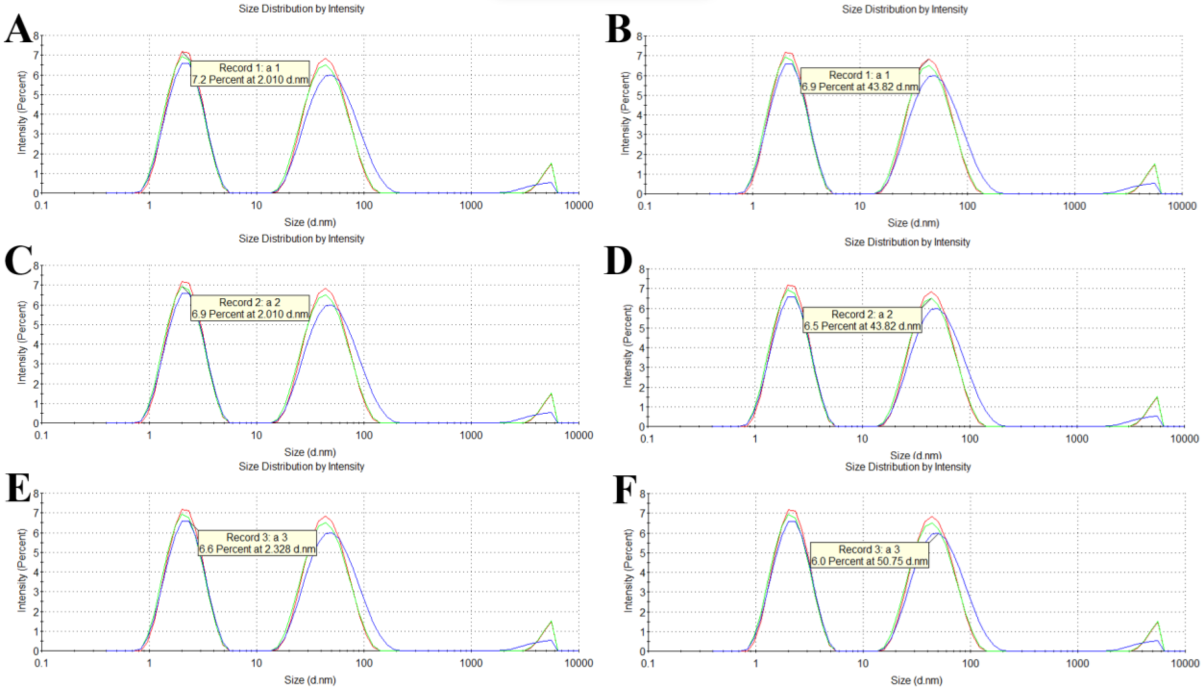


**Figure S1.** Size distribution of GNRs by intensity. (The same sample recorded 3 times.) A: the first peak of Record 1, **B:** the second peak of Record 2, **C:** the first peak of Record 2, **D:** the second peak of Record 2, **E:** the first peak of Record 3, **F:** the second peak of Record 3.

**Table S2.** Size distribution of GNRs by intensity of 0 min, 6 min, and 10 min of incubation under the optimized conditions.

| | Peak 1 | Peak 2 | Peak 1 Average | Peak 1 RSD | Peak 2 Average | Peak 2 RSD |
|---|---|---|---|---|---|---|
| 0 min-1 | 2.01 | 42.82 | 2.12 | 0.18 | 46.13 | 4.00 |
| 0 min-2 | 2.01 | 43.82 | | | | |
| 0 min-3 | 2.33 | 50.75 | | | | |
| 6 min-1 | 10.10 | 68.06 | 10.63 | 0.92 | 83.54 | 13.41 |
| 6 min-2 | 11.70 | 91.28 | | | | |
| 6 min-3 | 10.10 | 91.28 | | | | |
| 10 min-1 | 24.36 | 164.20 | 22.75 | 6.41 | 156.73 | 12.93 |
| 10 min-2 | 28.21 | 164.20 | | | | |
| 10 min-3 | 15.69 | 141.80 | | | | |

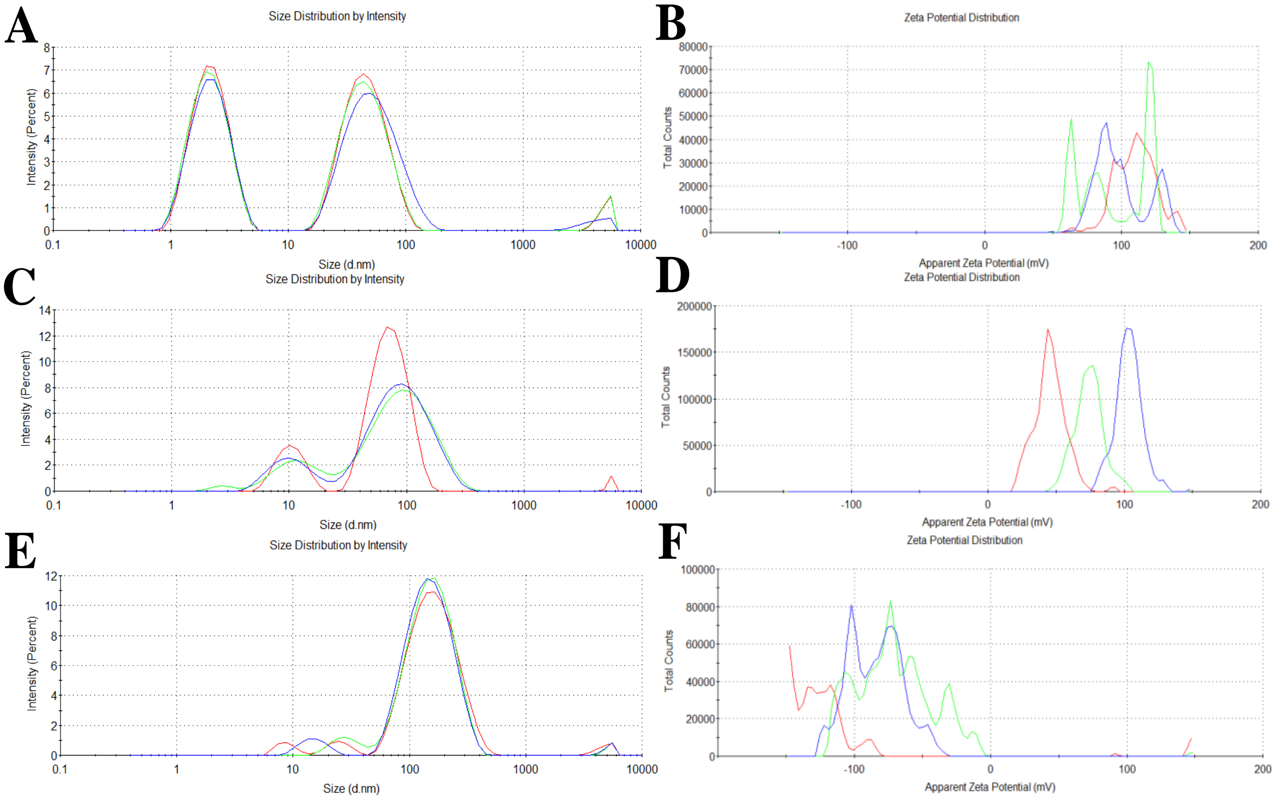



**Figure S2.** Dynamic Light Scattering and Zeta Potential measurements of GNRs (**A** and **B**), GNRs after 6 min of incubation (**C** and **D**) and 10 min of incubation (**E** and **F**) at 60°C after the addition of Tel24 and HCl. Experimental conditions: [HCl]=28.0 mM, [Tel24]=0.64 µM.

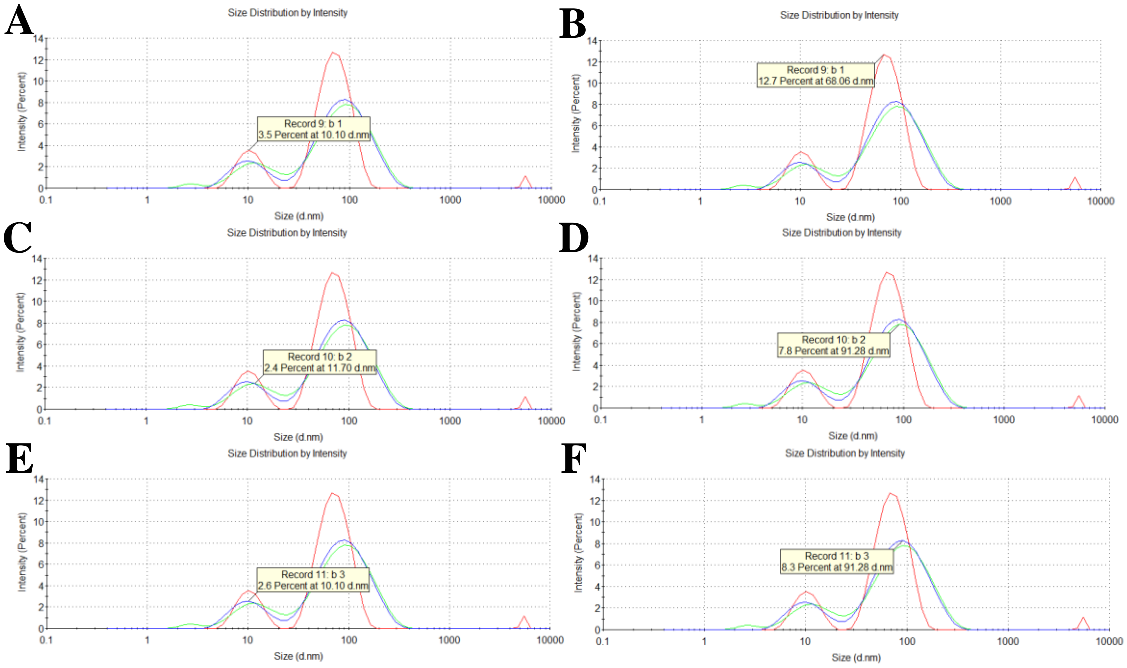



**Figure S3.** Size distribution of GNRs by intensity after 6 min incubation under optimized conditions. (Same sample recorded 3 times.) **A:** the first peak of Record 1, **B:** the second peak of Record 2, **C:** the first peak of Record 2, **D:** the second peak of Record 2, **E:** the first peak of Record 3, **F:** the second peak of Record 3.

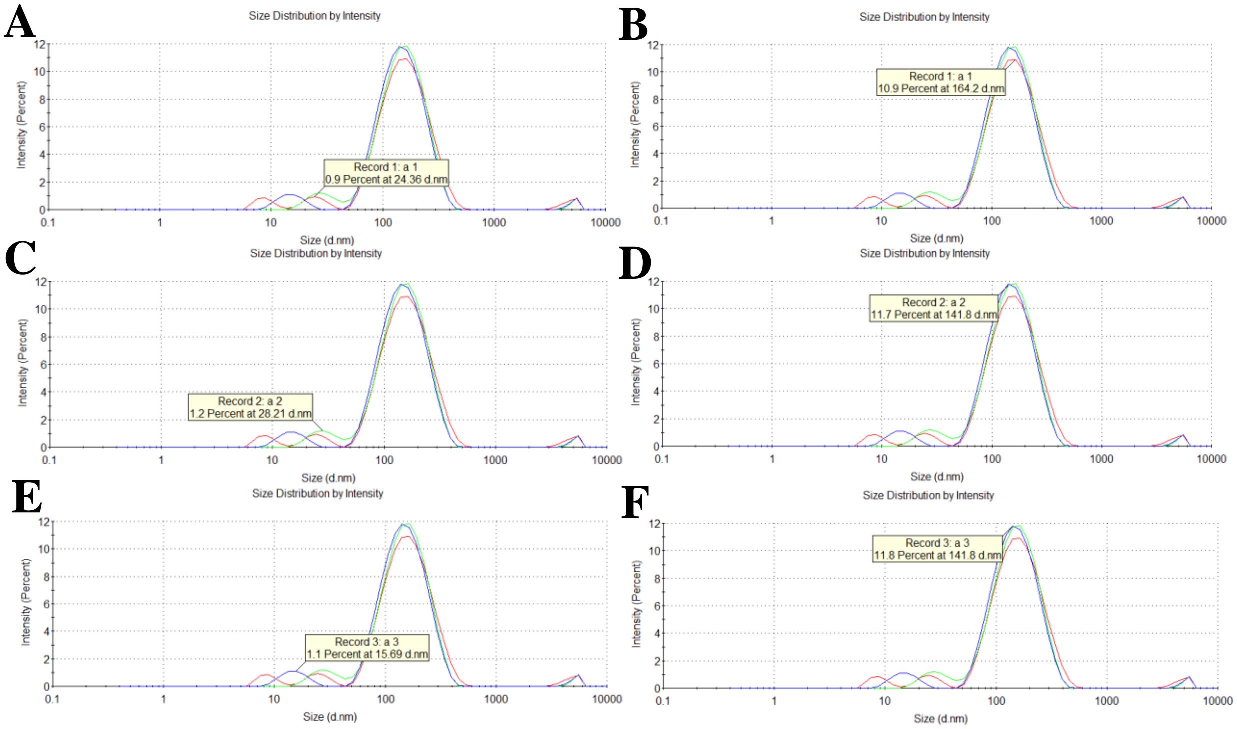


**Figure S4.** Size distribution of GNRs by intensity after 10 min incubation under optimized conditions. (The same sample recorded 3 times.) **A:** the first peak of Record 1, **B:** the second peak of Record 2, **C:** the first peak of Record 2, **D:** the second peak of Record 2, **E:** the first peak of Record 3, **F:** the second peak of Record 3.

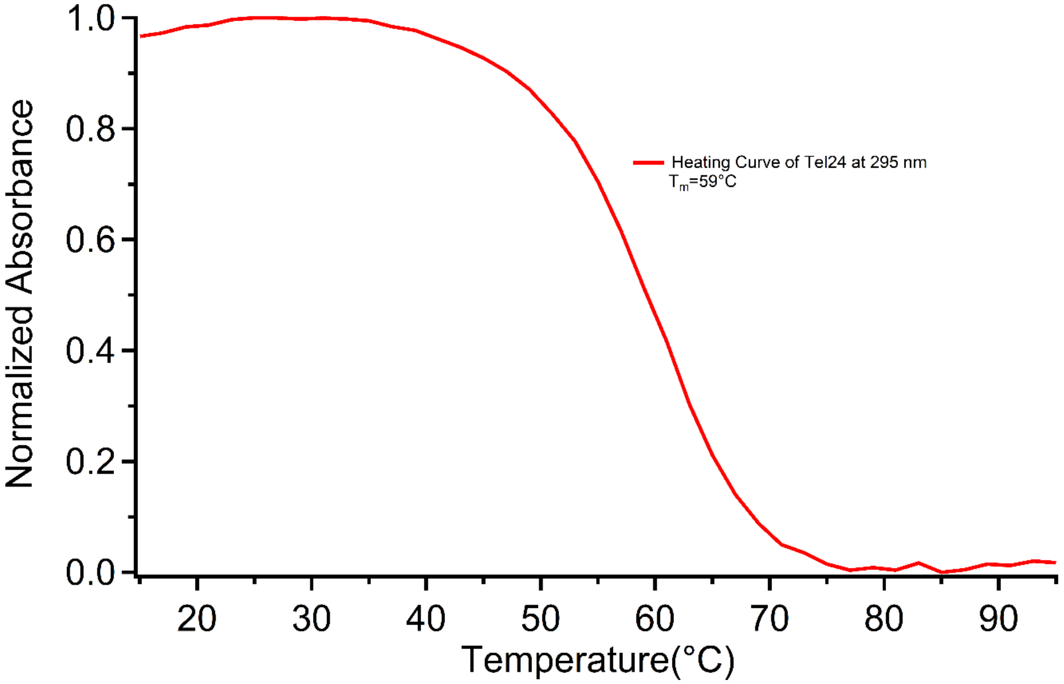


**Figure S5.** UV-vis thermal denaturation profile of 2.0 µM of Tel24.

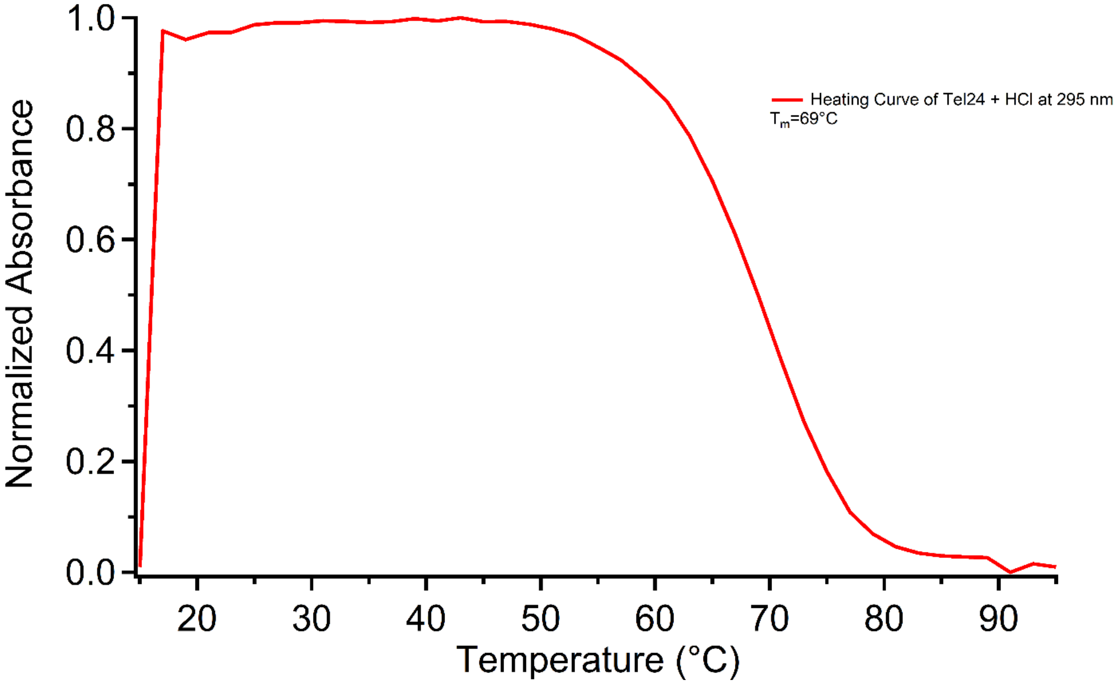


**Figure S6.** UV-vis thermal denaturation profile of 2.0 µM of Tel24 in the presence of 28.0 mM HCl.

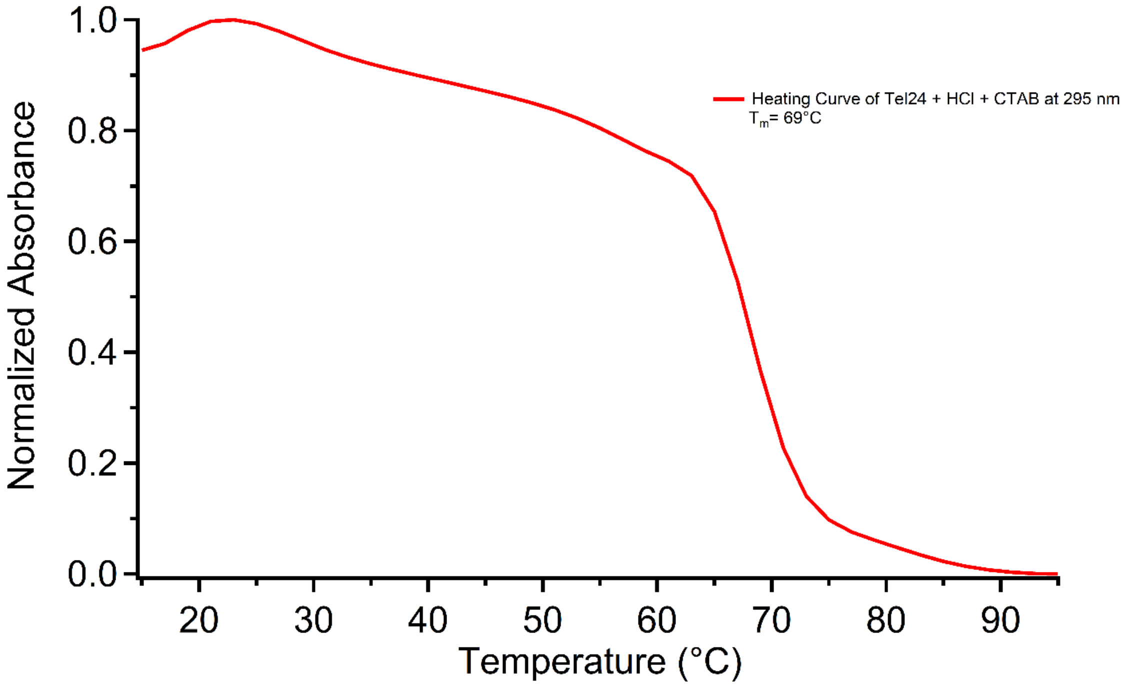


**Figure S7.** UV-vis thermal denaturation profile of 2.0 μM of Tel24 in the presence of 28.0 mM HCl and 0.01 M CTAB.

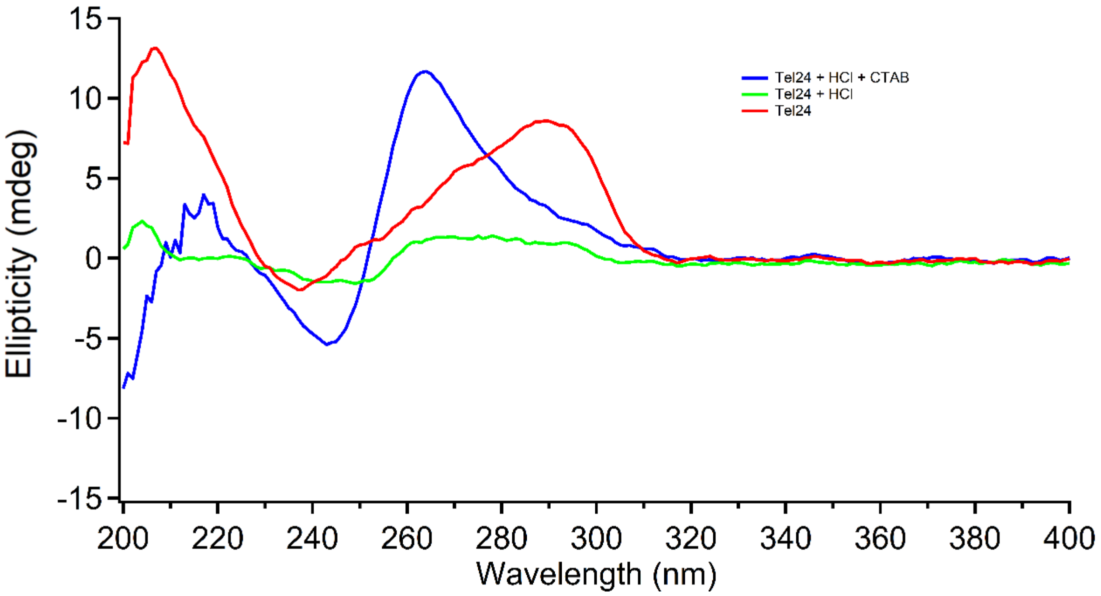


**Figure S8.** CD spectra of Tel24, Tel24 + HCl, and Tel24 + HCl + CTAB. Experimental conditions: [Tel24]=2.0 μM, [HCl]=28.0 mM, [CTAB]=0.01 M.

### S2. Comparison of CD results with the published reports in the literature

Yan et al. [8] conducted a study that monitored the pH-induced conformational change of G4s. The CD was used in the study to monitor the change in G4 conformation. When human telomeric G4, HTel $(GGGTTA)_3GGG$, was annealed at an acidic pH in a $K^+$-containing environment, its conformation changed from hybrid to antiparallel. A conformational shift occurred as a result of the pH gradually changing from 7 to 4.5 where the G4 structure was disrupted at lower pH levels. When it was annealed at a pH lower than 3.5, its structure collapsed. Nevertheless, once they formed, the G4s at an acidic pH were very stable. According to their findings, there was no conformational change observed in other naturally occurring G4 types, including bcl-2, c-myc, RET, KRAS, and ILPR. Given that all of these G4 structures had identical three tetrad cores, they hypothesized that the existence of a specific loop sequence may be the cause of this topological conformation. To verify this hypothesis, G4s with similar TTAGGG sequences were analyzed. Except for the tetramer G4 without loops, all of the investigated G4s were susceptible to the pH shift in various amounts. This topological change may have resulted from rearranging the loops since the $H^+$ may have disrupted their interaction. They proposed that the water network [9] or partial protonation of A [10] (pKa is 4.1 [11]) was the source of this transformation.

In another study, Ho and Chang [12] investigated the effect of reverse micelles (RM) on Hum22 ($AGGG(TTAGGG)_3$) structures. The melting temperature of Hum22 was found to be 50.3°C in potassium buffer and to increase to 75.5°C when both CTAB and potassium buffer were present. Furthermore, no conformational change of Hum22 was observed during the CD experiments. They concluded that RM created by CTAB did not alter conformation and instead made G4 more stable.

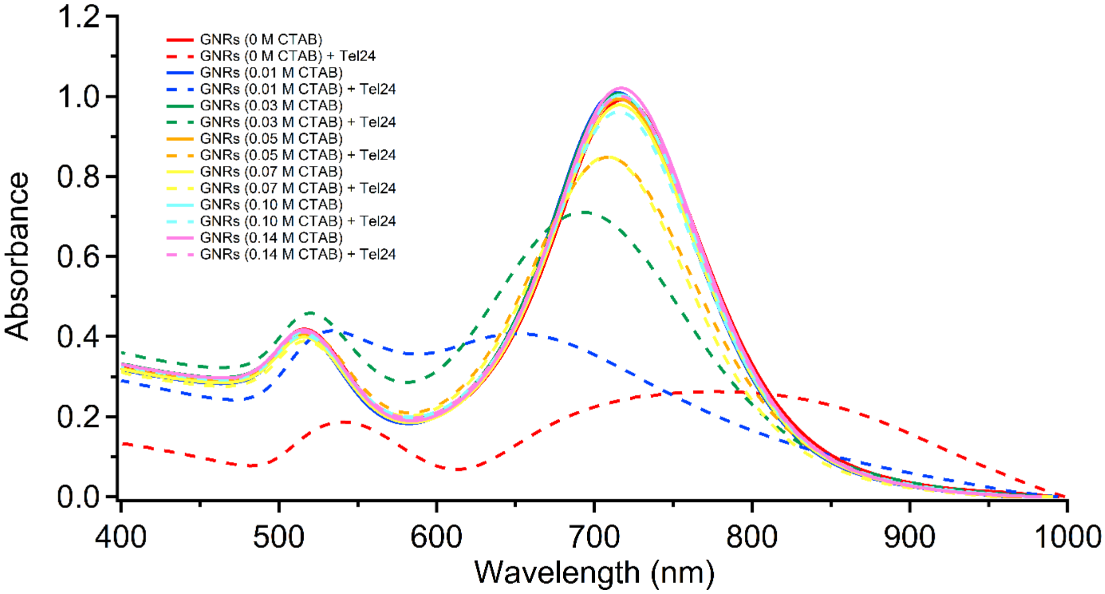


**Figure S9.** UV-vis absorption spectra of the GNRs upon the addition of Tel24 with different concentrations of CTAB (0-0.14 M). Experimental conditions: [HCl]=28.0 mM, [Tel24]=0.64 μM, Temperature: 60°C, after 10 min of mixing.

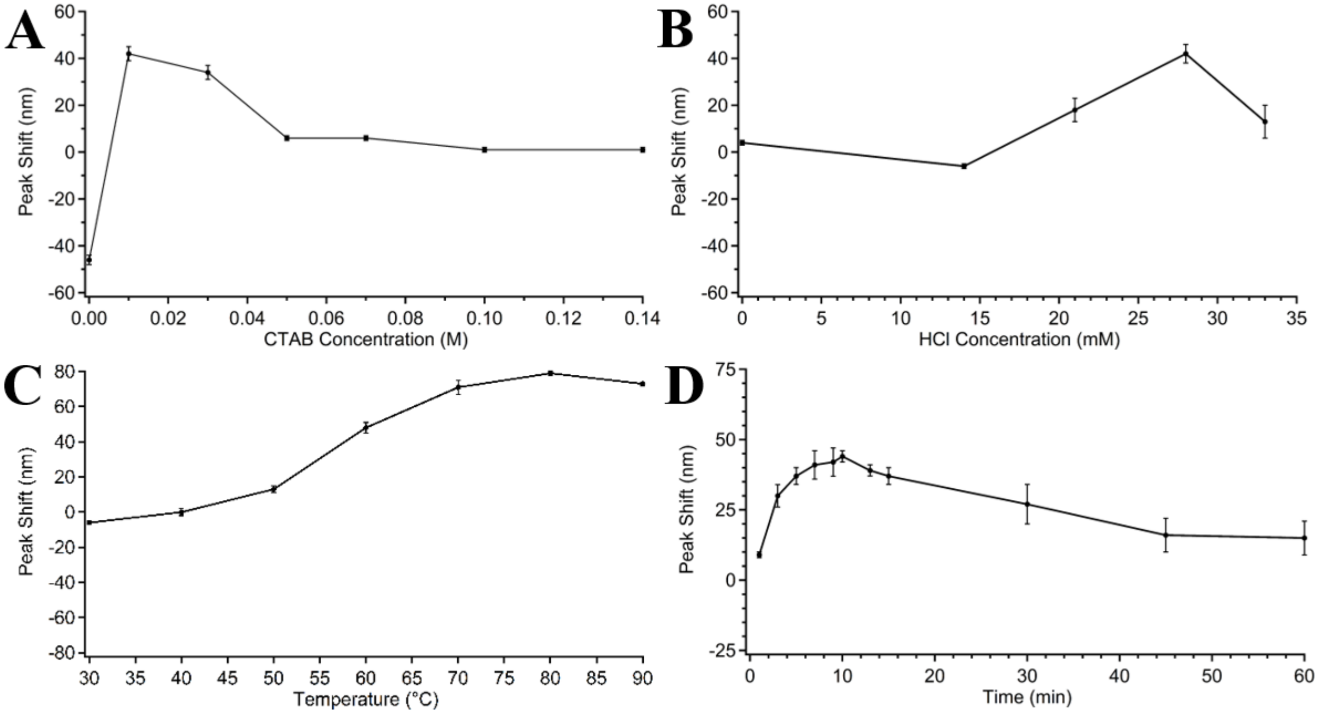



**Figure S10**. The effect of **A**: CTAB concentration, **B**: HCl concentration, **C**: incubation temperature, and **D**: reaction time on the response of GNRs to Tel24. The error bars indicate SD (n= 3).

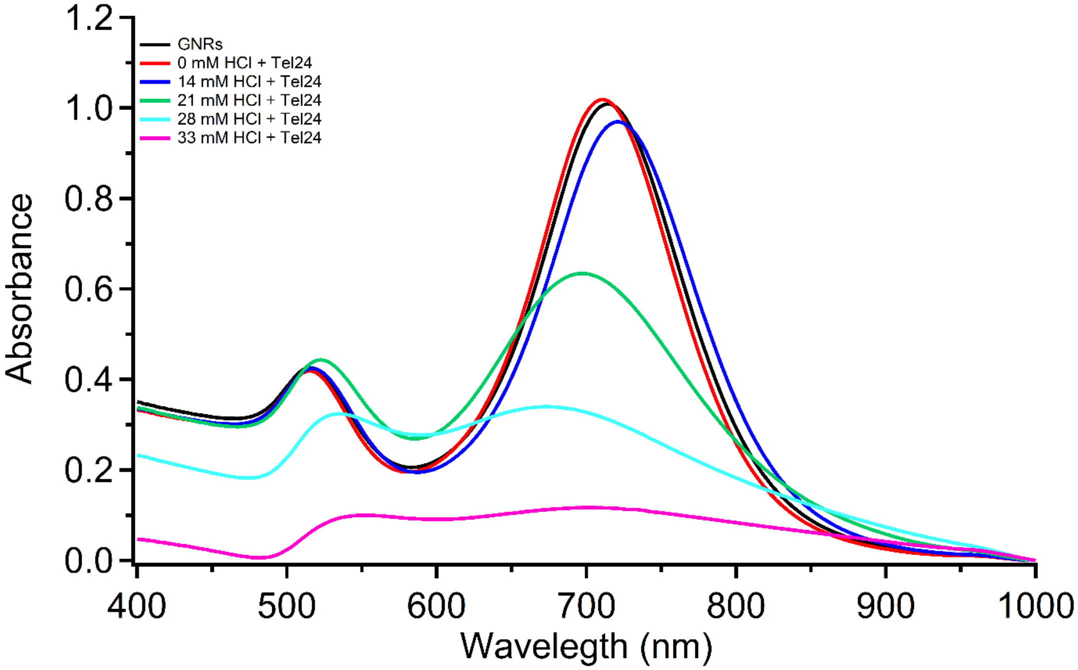


**Figure S11.** UV-vis absorption spectra of the GNRs upon the addition of Tel24 with different concentrations of HCl (0-33.0 mM). Experimental conditions: [CTAB]=0.01 M, [Tel24]=0.64 μM, Temperature: 60°C, after 10 min of mixing.

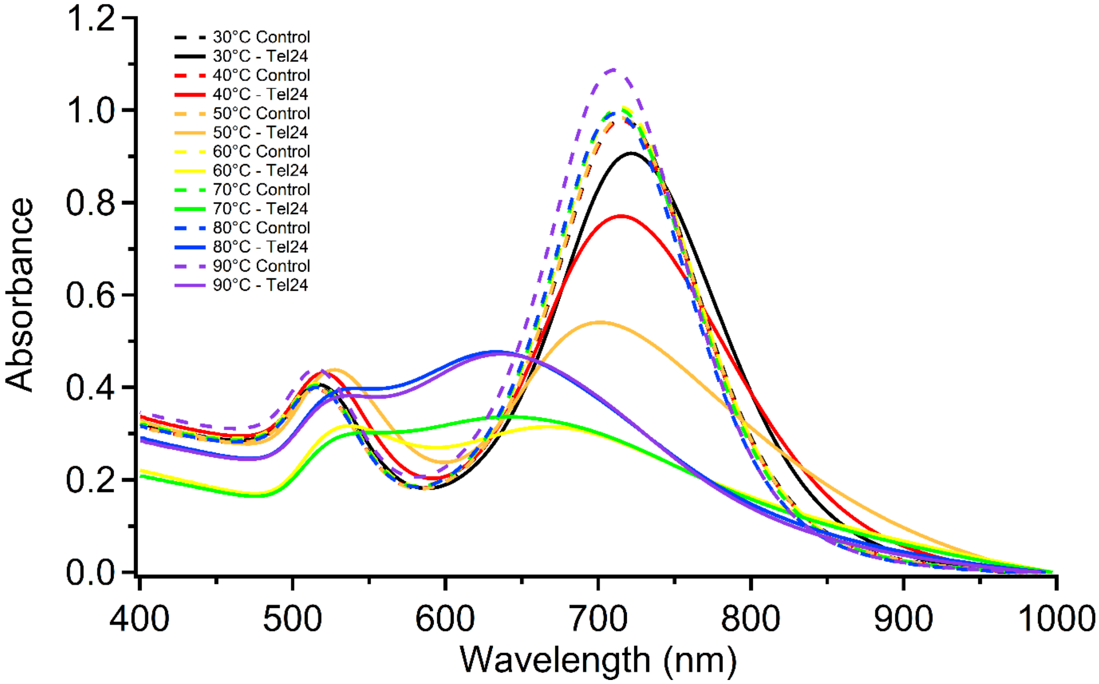


**Figure S12**. UV-vis absorption spectra of the GNRs upon the addition of Tel24 at different temperatures (30-80°C). Experimental conditions: [CTAB]=0.01 M, [Tel24]=0.64 µM, after 10 min of mixing.

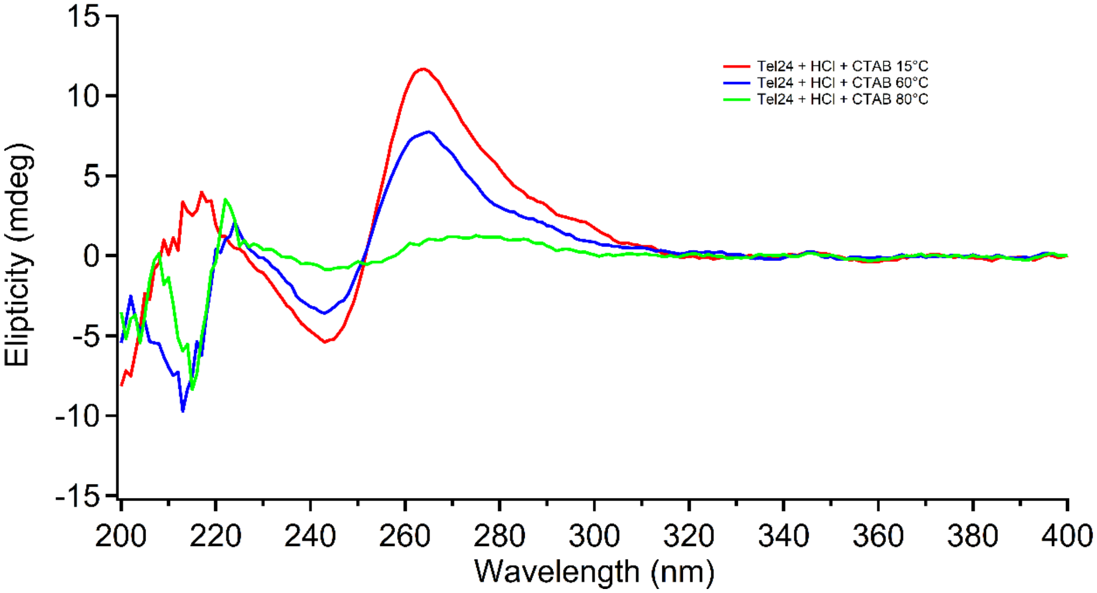


**Figure S13.** CD spectra of 2.0 µM Tel24 in the presence of HCl and CTAB at 15°C, 60°C and 80°C. Experimental conditions: [Tel24]=2.0 µM, [HCl]=28.0 mM, [CTAB]=0.01 M.

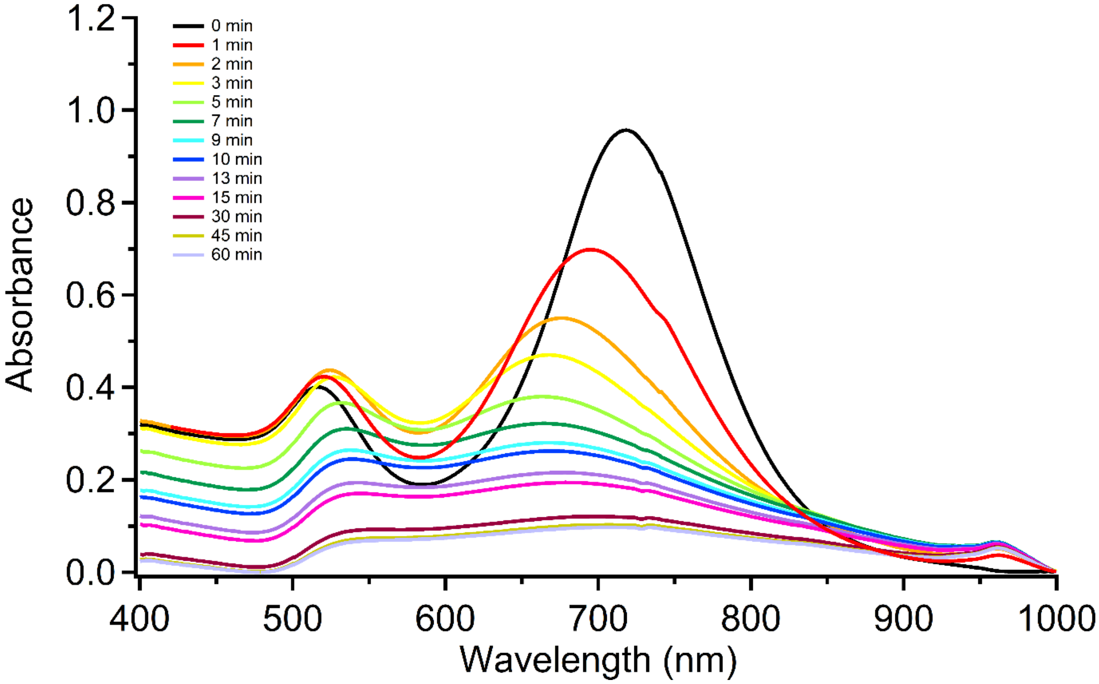


**Figure S14.** UV-vis absorption spectra of the GNRs upon the addition of the target analyte for 0-60 min. Experimental conditions: [CTAB]=0.01 M, [HCl]=28.0 mM, [Tel24]=0.64 µM, Temperature: 60°C.

### S3. Additional details about the proposed mechanism

The primary explanation for aggregation in the system is the charge-neutralization phenomenon of the GNRs. CTAB is a quaternary amine, which has a positive charge on nitrogen accompanied by a solvated bromide as the counterion [13]. Because of the repulsions between the identical charges, positively charged CTAB-GNRs are known to be stable and form disordered assemblies in solution [14]. The addition of negatively charged DNA has been shown to cause self-assembly at low DNA concentrations and aggregation at high DNA concentrations due to partial charge neutralization and/or removal of the CTAB from the surface of the GNRs [15,16].

Additionally, it has been demonstrated that the acidic environment and DNA structure contribute to the induction of aggregation [17]. Sutter et al. [17] showed in another study utilizing thiolated adenine-rich oligonucleotide that GNRs will remain dispersed at neutral pH mostly because of the charge-charge repulsion between the negatively charged DNA strands on the GNRs. However, assembly/agglomeration is triggered when the pH is reduced from pH 7.0 to pH 4.0 as a result of the protonation of adenines and the formation of a double-stranded structure. Additionally, Das et al. [18] have demonstrated that the loading of thiolated DNA sequences onto CTAB-GNRs is influenced by the secondary structure of the DNA. It has been shown that hairpin structures have greater conjugation efficiency than dsDNA and that dsDNA has a higher conjugation efficiency than ssDNA. The length and sequence of the DNA do affect the colloidal behavior of the nanoparticles, according to several experiments conducted with different kinds of nanoparticles [16,19].

Another study by Kimura-Suda at al. [20] proved that an affinity order of $A > C \geq G > T$ has been seen in the adsorption of free nucleotides onto GNPs by particle aggregation. Accordingly, the induction of aggregation with Tel24 that had TTA loops compared to the Tel24m5, might be related to the higher affinity of adenines [20] to nanoparticles or due to the pronation at low pH as mentioned by Sutter et al. [17]. The change in configuration from TTA loops in Tel24 to TTT loops in Tel24m5 evidently stopped GNR aggregation.

In addition to the human telomeric G4 DNAs (Tel24 and Tel24m1), VEGF, Her2/Neu1, and Tel24m2 also caused a slight blue peak shift (about 13 nm) among all the nucleic acid structures examined during selectivity studies. Consequently, it was thought that the G4 topology could be the explanation behind this blue shift. To prove this hypothesis, thermal denaturation and CD studies were conducted with three different DNAs in addition to Tel24 and Tel24m1. VEGF, known from our results to cause a blue shift among the tested DNA structures, was selected as a positive reference. Pu22 and Tel24m3 were chosen as non-responding reference samples due to the negligible (almost zero) peak shifts observed. First, thermal denaturation studies were performed. The determined melting temperatures of the oligonucleotides, used to explain the mechanism, are tabulated in **Table S3**. In general, the addition of CTAB and HCl stabilized the DNA [12,21]. Subsequently, CD studies were performed, and the obtained results are presented in **Table S4**. As previously mentioned, our main analyte (Tel24 G4) possessed a parallel topology in the presence of HCl and CTAB [22]. Tel24m1 and VEGF also exhibited parallel structures in the presence of CTAB and HCl, similar to Tel24 when incubated at 60℃ for 10 min. In contrast, both Pu22 and Tel23m3, to which our probe did not respond, were found to have random coil structures under the same conditions. These results support our hypothesis that the developed detection system might be showing a response to only G4s with a parallel folded topology in the presence of HCl and CTAB. Pu22 or Tel23m3, with their disrupted GGG planes, do not have such a topology.

As previously mentioned, the materials with greater reduction potential than the reduction potential of $Au^{+}/Au$, such as ferric ions [23,24], chromium ions [25–27] and copper ions [28,29], can directly etch GNRs. In addition, it was shown that the reduction potential of $Au^{+}/Au$ was reduced to 0.959 V from 1.69 V in the presence of $Br^{-}$ ions of CTAB [30]. The standard reduction potentials of guanosine and adenosine were estimated to be 1.58 V and 1.73 V, respectively [31]. Since both G and A have higher reduction potential than the $Au^{+}/Au$ pair, they can theoretically etch GNRs.

However, the topology of Tel24 might also be playing a role here. Firstly, the response of the system was altered when the G-tetrad planes of Tel24 were disrupted in several ways (Tel24m2, Tel24m3, Tel24m4, Tel24m5). For example, when the guanine modification is only affecting a single plane as in the cases of Tel24m2 or Tel24m4, the probe still showed a response with a 13 nm peak shift and a 7 nm peak shift, respectively, which may indicate a relatively mild destabilization of the structure. However, when all three guanines were replaced, affecting all three planes (Tel24m3), no significant peak shift was observed. These observations indicated that the formation of G-tetrads could also play an important role in the etching of the GNR probes.

Moreover, Tel24m5 was altered to change the TTA loop sequence of the target G4 to TTT. This change resulted almost in a complete loss of response of the system supporting the idea of the contribution of adenine to the etching mechanism. In addition, G4 structures that caused lower blue shifts from human telomeric G4s, Tel24m2, VEGF, and Her2/Neu1, also contain adenine in their loop sequences.

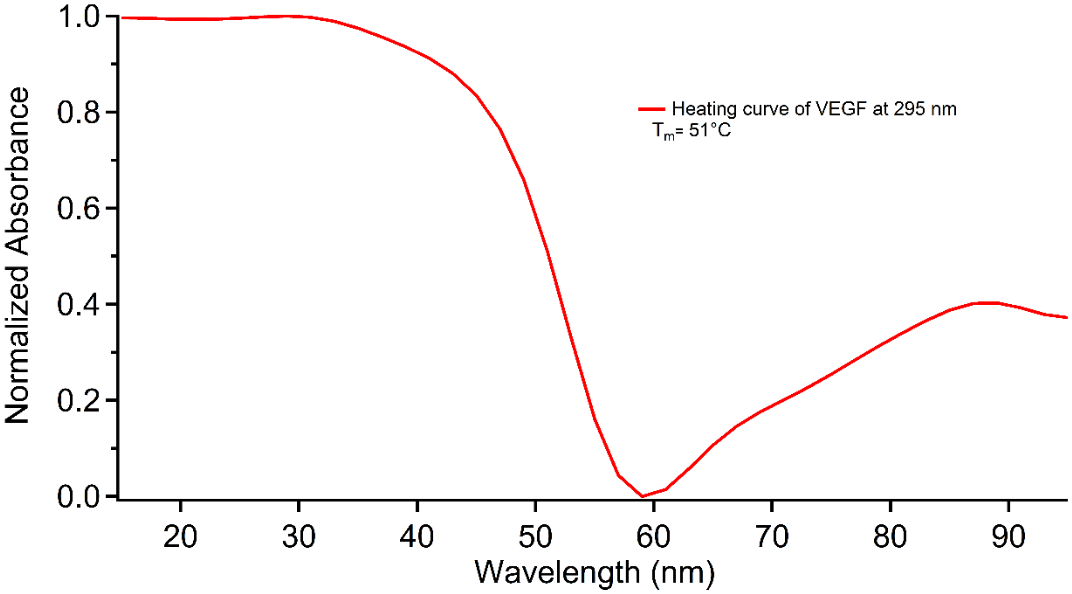


**Figure S15.** UV-vis thermal denaturation profile of 2.0 μM of VEGF.

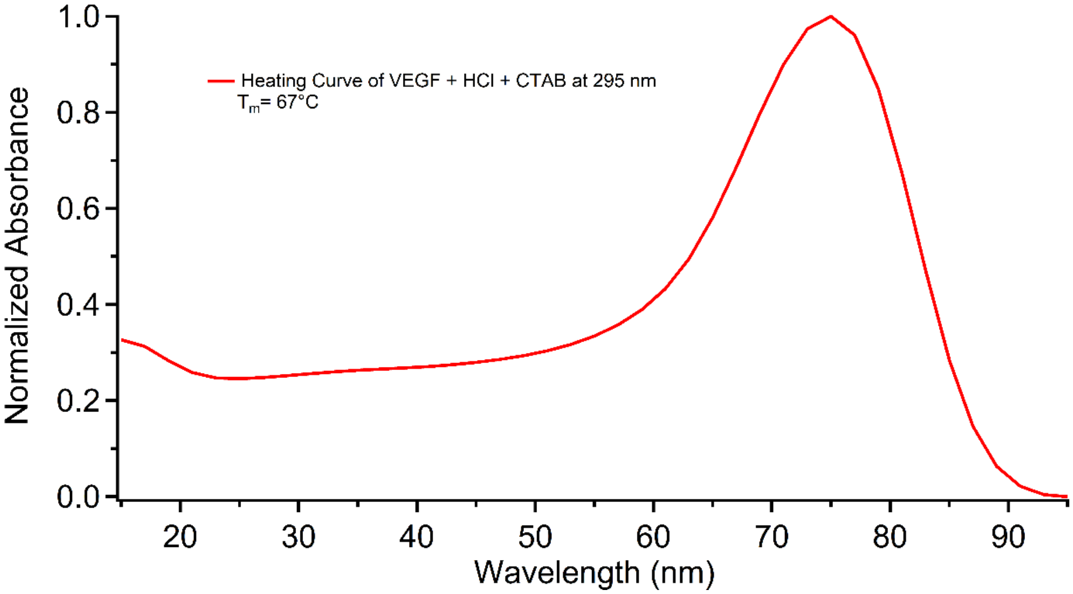


**Figure S16**. UV-vis thermal denaturation profile of 2.0 μM of VEGF in the presence of 28.0 mM HCl and 0.01 M CTAB.

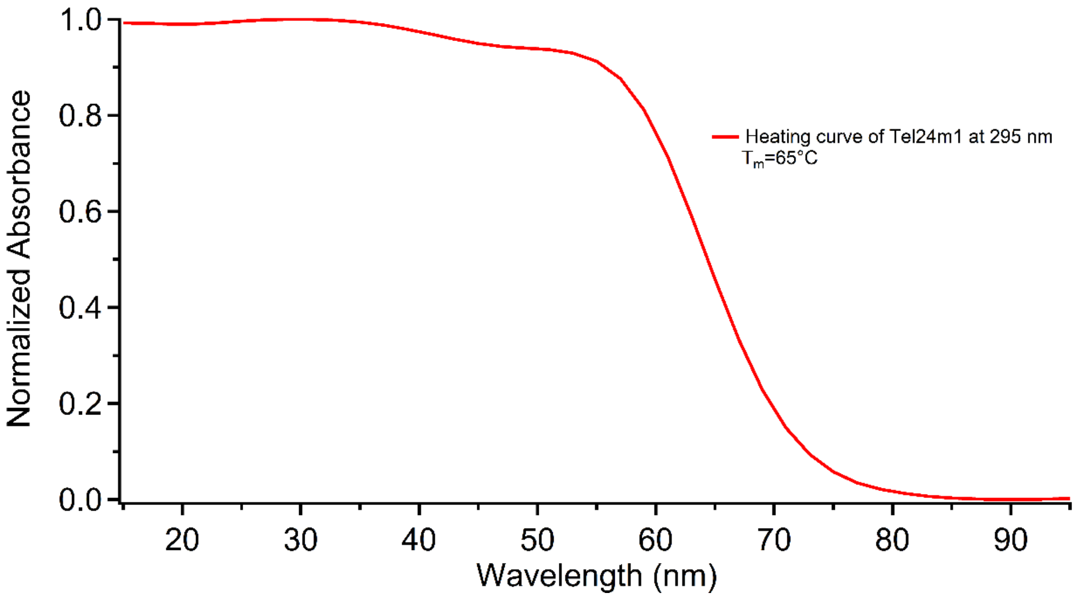


**Figure S17.** UV-vis thermal denaturation profile of 2.0 μM of Tel24m1.

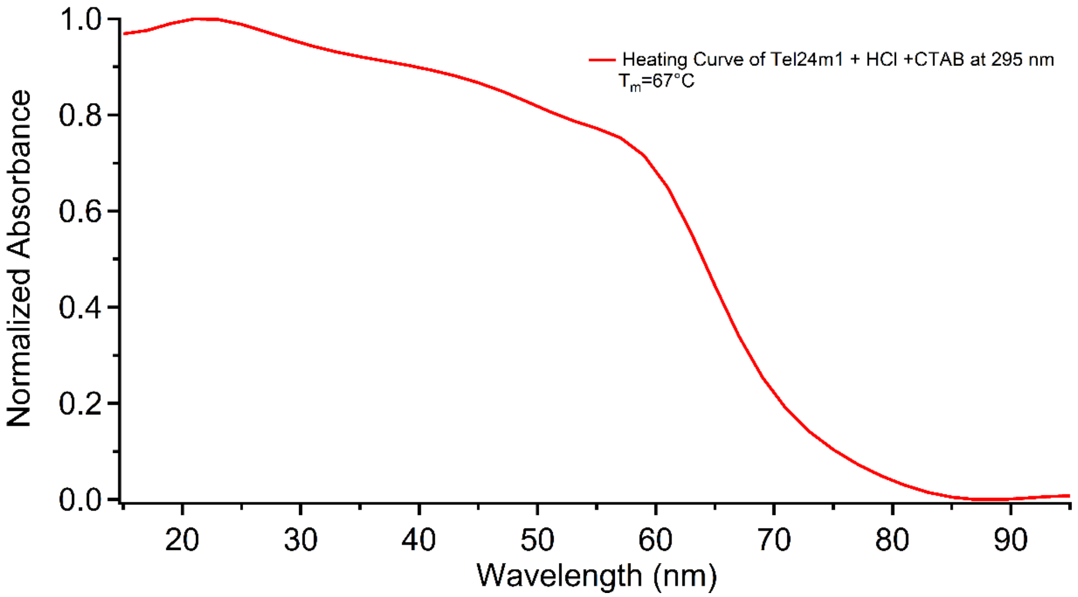


**Figure S18.** UV-vis thermal denaturation profile of 2.0 μM of Tel24m1 in the presence of 28.0 mM HCl and 0.01 M CTAB.

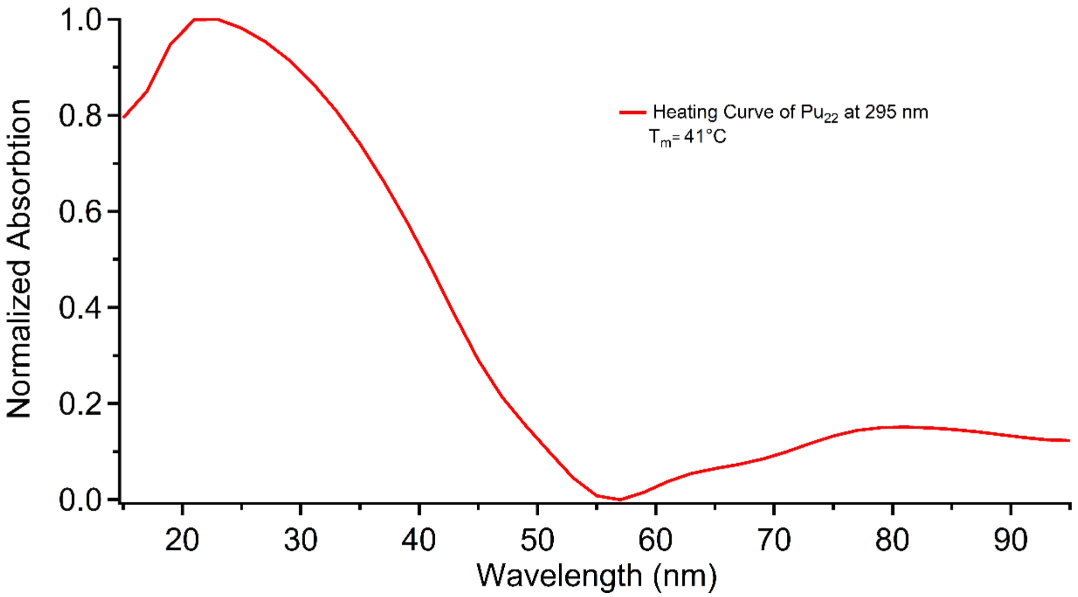


**Figure S19.** UV-vis thermal denaturation profile of 2.0 μM of Pu22.

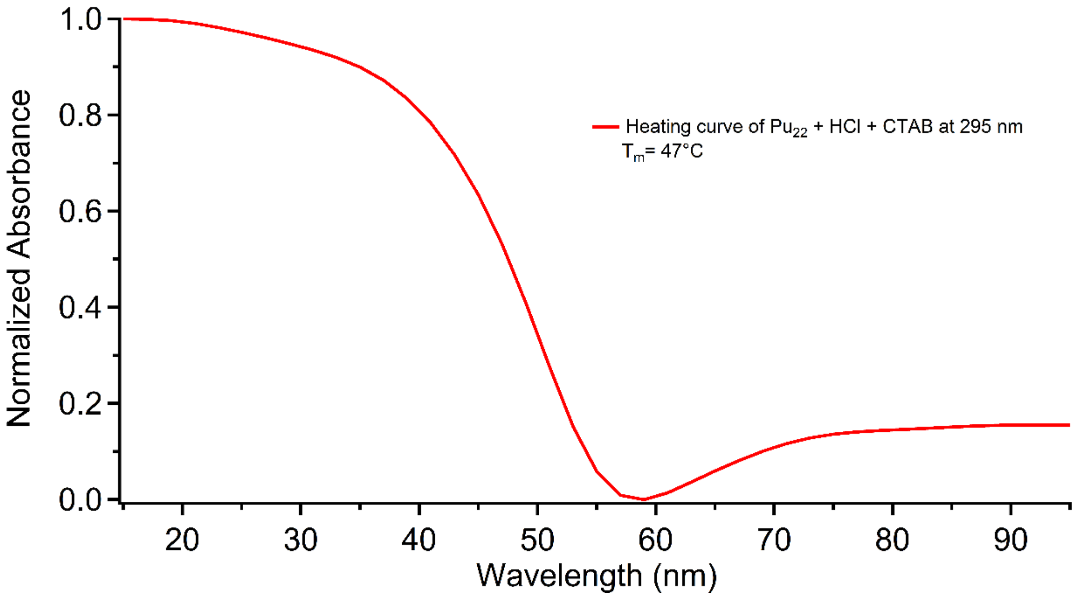


**Figure S20.** UV-vis thermal denaturation profile of 2.0 μM of Pu22 in the presence of 28.0 mM HCl and 0.01 M CTAB.

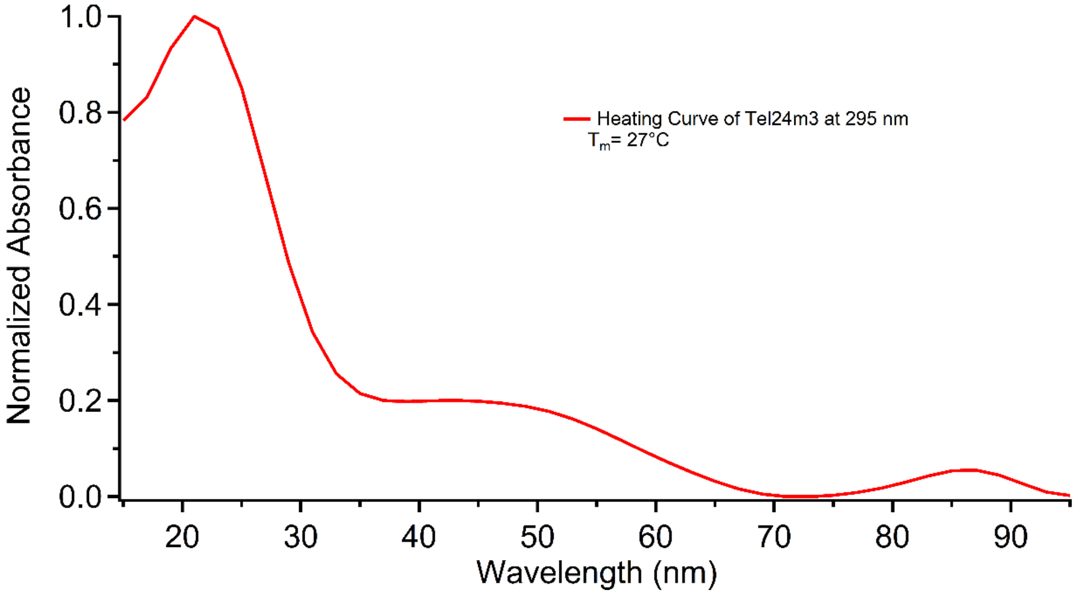



**Figure S21.** UV-vis thermal denaturation profile of 2.0 μM of Tel24m3.

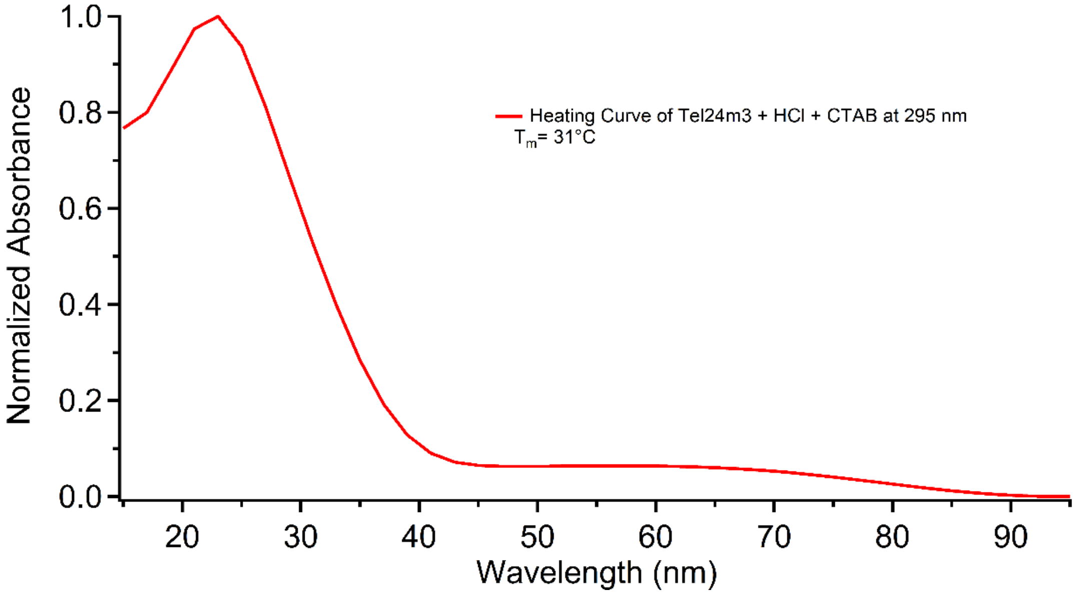



**Figure S22.** UV-vis thermal denaturation profile of 2.0 μM of Tel24m3 in the presence of 28.0 mM HCl and 0.01 M CTAB.

**Table S3.** Melting temperatures of several oligonucleotides.

| Samples | Melting Temperature (℃) |
| --- | --- |
| Tel24 | 59 (**Figure S5**) |
| Tel24+HCl+CTAB | 69 (**Figure S6**) |
| VEGF | 51 (**Figure S15**) |
| VEGF+HCl+CTAB | 67 (**Figure S16**) |
| Tel24m1 | 65 (**Figure S17**) |
| Tel24m1+HCl+CTAB | 67 (**Figure S18**) |
| Pu22 | 41 (**Figure S19**) |
| Pu22+HCl+CTAB | 47 (**Figure S20**) |
| Tel24m3 | 27 (**Figure S21**) |
| Tel24m3+HCl+CTAB | 31 (**Figure S22**) |

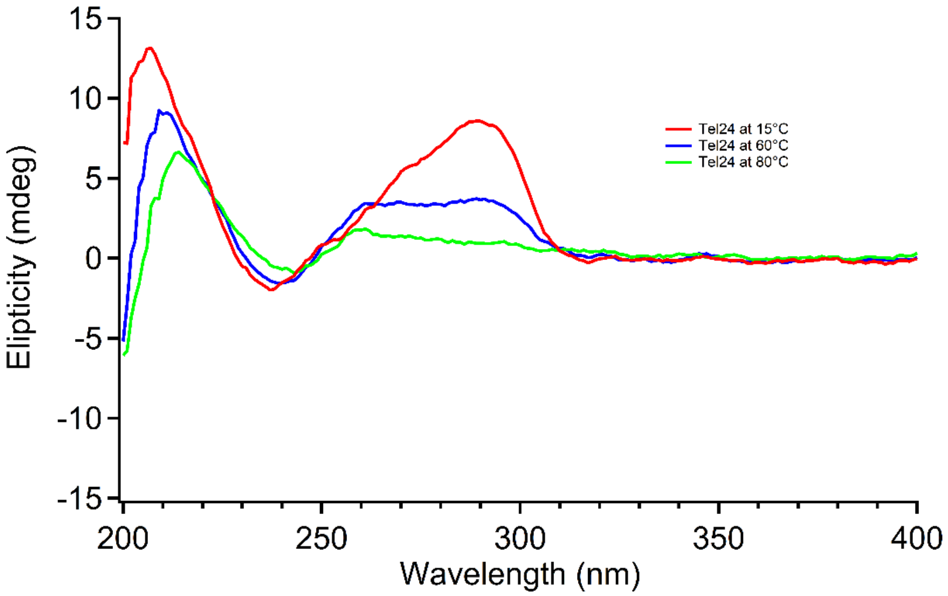


**Figure S23.** CD spectra of Tel24 at 15°C, 60°C and 80°C.

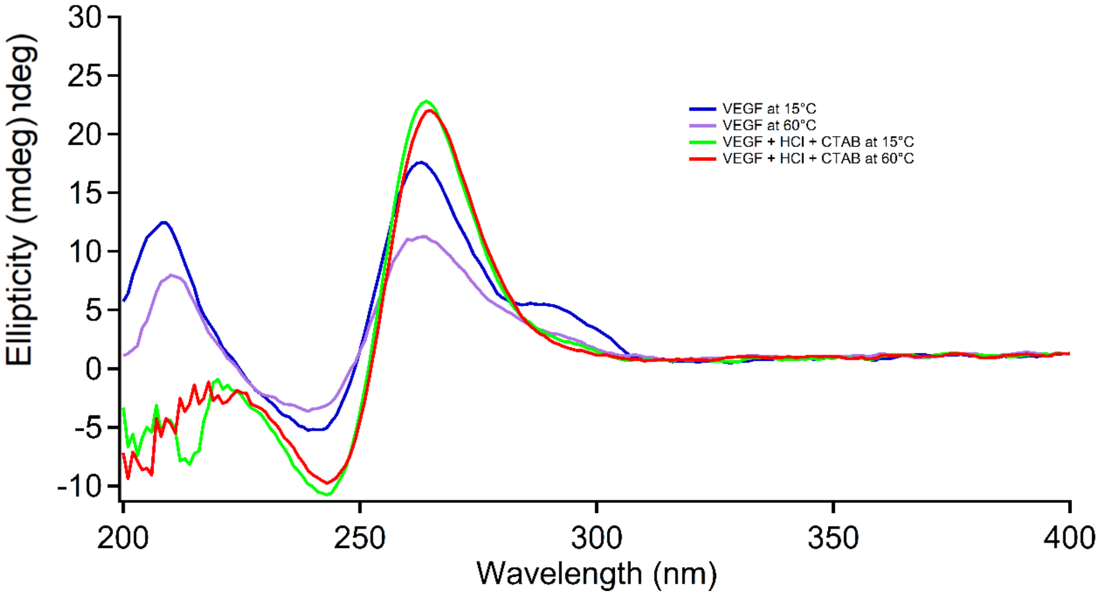


**Figure S24.** CD spectra of VEGF, VEGF + HCl, and VEGF + HCl + CTAB. Experimental conditions: [VEGF]=2.0 μM, [HCl]=28.0 mM, [CTAB]=0.01 M.

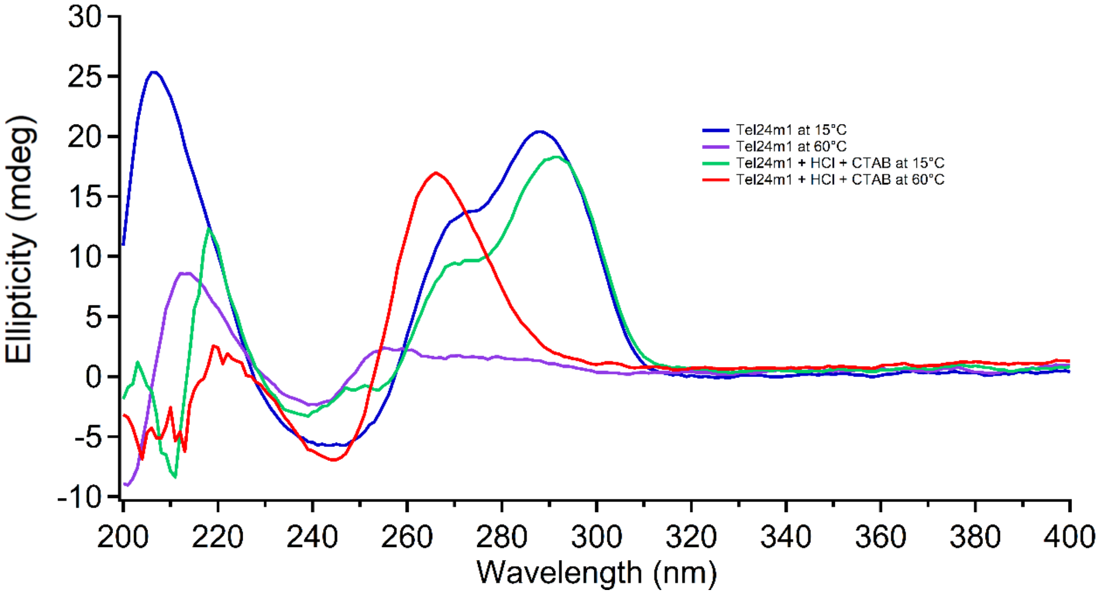


**Figure S25.** CD spectra of Tel24m1, Tel24m1 + HCl, and Tel24m1 + HCl + CTAB. Experimental conditions: [Tel24m1]=2.0 μM, [HCl]=28.0 mM, [CTAB]=0.01 M and Measurement temperature=15°C.

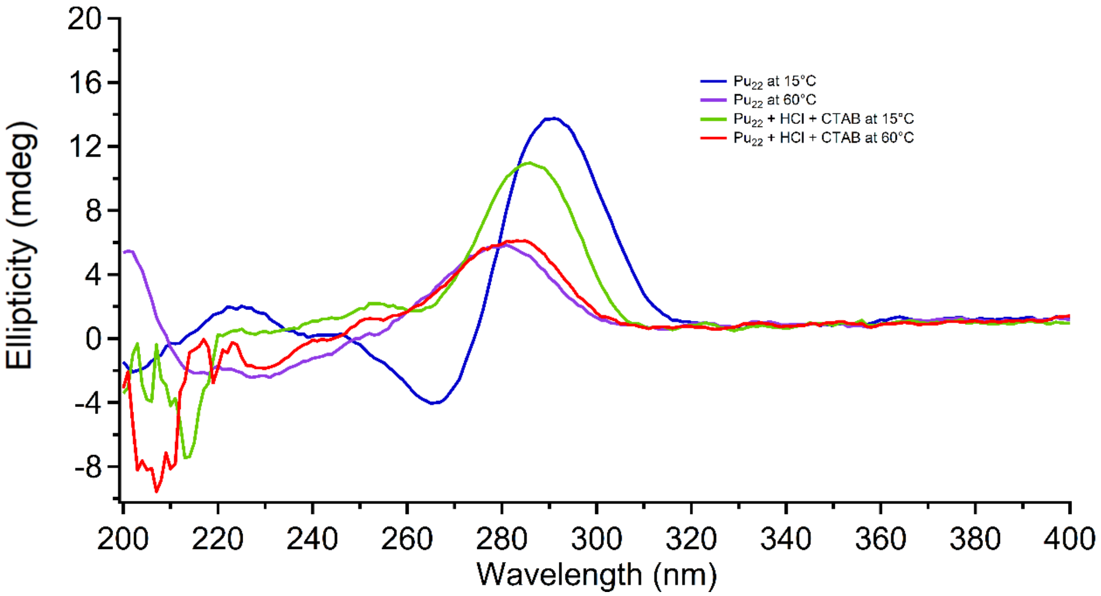


**Figure S26.** CD spectra of Pu22, Pu22 + HCl, and Pu22 + HCl + CTAB. Experimental conditions: [Pu22]=2.0 μM, [HCl]=28.0 mM, [CTAB]=0.01 M and Measurement temperature=15°C.

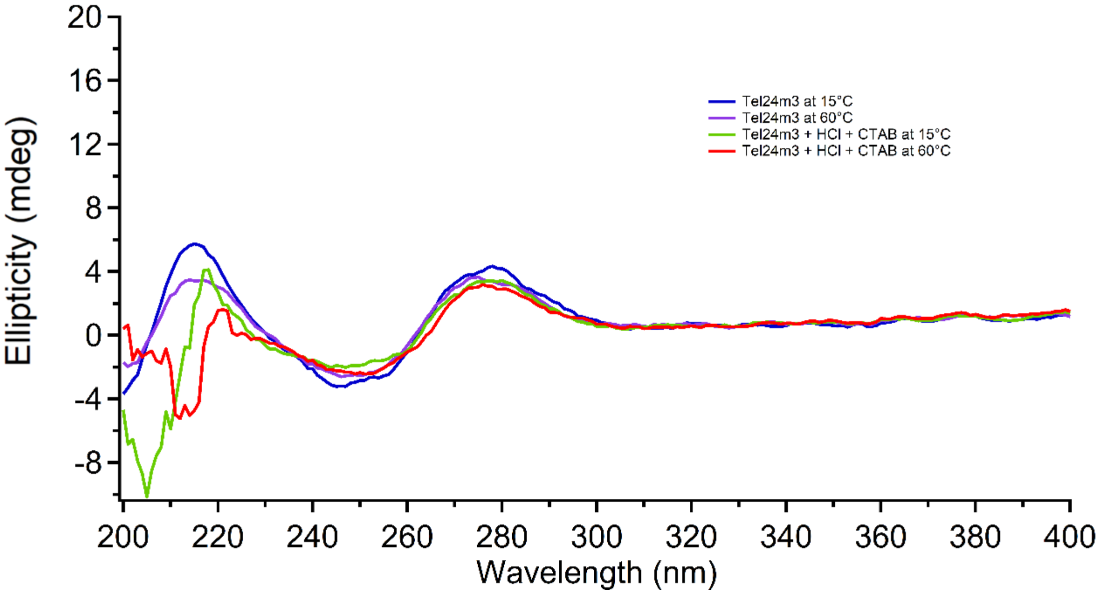


**Figure S27.** CD spectra of Tel24m3, Tel24m3 + HCl, and Tel24m3 + HCl + CTAB. Experimental conditions: [Tel24m3]=2.0 μM, [HCl]=28.0 mM, [CTAB]=0.01 M and Measurement temperature=15°C.

**Table S4.** Wavelengths of maxima and minima peaks and topologies of several oligonucleotides according to CD studies.

| Samples | Max 1 (nm) | Max 2 (nm) | Min (nm) | Topology |
| --- | --- | --- | --- | --- |
| Tel24 (15℃) | 289 | 271 | 237 | Hybrid (**Figure S23**) |
| Tel24 (60℃) | 289 | 270 | 240 | Hybrid (**Figure S23**) |
| Tel24+HCl+CTAB (15℃) | 264 | - | 244 | Parallel (**Figure S13**) |
| Tel24+HCl+CTAB (60℃) | 264 | - | 243 | Parallel (**Figure S13**) |
| VEGF (15℃) | 263 | - | 240 | Parallel (**Figure S24**) |
| VEGF (60℃) | 262 | - | 240 | Parallel (**Figure S24**) |
| VEGF+HCl+CTAB (15℃) | 264 | - | 243 | Parallel (**Figure S24** ) |
| VEGF+HCl+CTAB (60℃) | 266 | - | 245 | Parallel (**Figure S24**) |
| Tel24m1 (15℃) | 288 | 271 | 245 | Hybrid (**Figure S25**) |
| Tel24m1 (60℃) | - | 256 | - | Random coil (**Figure S25**) |
| Tel24m1+HCl+CTAB (15℃) | 291 | 270 | 240 | Hybrid (**Figure S25**) |
| Tel24m1+HCl+CTAB (60℃) | 266 | - | 245 | Parallel (**Figure S25** ) |
| Pu22 (15℃) | 290 | 244 | 266 | Anti-Parallel (**Figure S26**) |
| Pu22 (60℃) | 280 | - | 228 | Random coil (**Figure S26**) |
| Pu22+HCl+CTAB (15℃) | 285 | 253 | 214 | Random coil (**Figure S26**) |
| Pu22+HCl+CTAB (60℃) | 283 | 251 | 229 | Random coil (**Figure S26**) |
| Tel24m3 (15℃) | 277 | - | 245 | Random coil (**Figure S27**) |
| Tel24m3 (60℃) | 274 | - | 246 | Random coil (**Figure S27**) |
| Tel24m3+HCl+CTAB (15℃) | 278 | - | 248 | Random coil (**Figure S27**) |
| Tel24m3+HCl+CTAB (60℃) | 276 | - | 251 | Random coil (**Figure S27**) |
